# Sarcoplasmic Reticulum Calcium Loading Encodes Short-Term Memory in Cardiac Pacemaker Cells

**DOI:** 10.64898/2026.12.17.774833

**Authors:** Isabella K He, Akihiro Okamura, Alexander V Maltsev, Michael Wang, Edward G Lakatta, Victor A Maltsev

## Abstract

The sinoatrial node (SAN) generates cardiac rhythm through a distributed, heterogeneous network of pacemaker cells spanning robust automaticity to dormancy. In neural and other distributed excitable networks, internal state variables retaining recent activity history allow heterogeneous elements to be recruited flexibly, thereby supporting adaptive collective output. An analogous mechanism in the SAN could determine whether temporarily dormant or slow-firing cells remain silent or join the active pacemaker population. The mechanism underlying this post-stimulus memory remains unclear. Using perforated-patch recordings and calcium imaging in isolated rabbit SAN cells, we exposed dormant and slow-firing cells to 10-second sine-wave or noise-current injections to evoke action potential (AP) firing. Following stimulus cessation, dormant cells continued firing, whereas slow-firing cells accelerated their firing state, indicating a cellular short-term memory effect. Simultaneous membrane potential and calcium recordings revealed that stimulation elevated intracellular calcium signals, which persisted alongside post-stimulus APs. During SERCA inhibition by cyclopiazonic acid, post-stimulus memory was lost in all eight cells that retained one AP per stimulus cycle. Multiscale model simulations at the subcellular, cellular, and tissue levels provided insights into the memory mechanisms, emphasizing the importance of sarcoplasmic reticulum (SR) calcium loading and L-type calcium channels, particularly the more negative activation range of the Cav1.3 isoform. In simulated heterogeneous SAN tissue, cells possessing SR-based memory sustained firing during local cholinergic inhibition and prevented sinus arrest. Thus, SERCA-dependent SR calcium loading serves as a short-term memory mechanism, providing a biophysical substrate for pacemaker reserve recruitment and local signal integration within the SAN network.

**SUMMARY:** Electrical stimulation recruits dormant and slow-firing sinoatrial node cells into a transient firing-permissive state through SERCA-dependent sarcoplasmic reticulum calcium loading. In a simulated sinoatrial network, this memory sustains firing and prevents arrest during local cholinergic inhibition.

## INTRODUCTION

Although the sinoatrial node (SAN) generates each heartbeat as a unified macroscopic impulse, its activity emerges from a heterogeneous collective of pacemaker cells that differ in morphology, ion-channel expression, and calcium-cycling properties (Boyett et al., 2000). Recent structural and functional studies support viewing the SAN as a distributed signaling network in which firing and non-firing cells coexist, and local calcium signals vary in space, amplitude, and phase, with their partial synchronization driving each impulse (Bychkov et al., 2020; Okamura et al., 2026; Tagirova et al., 2026). Furthermore, this HCN4-expressing pacemaker-cell meshwork is closely integrated with a heterogeneous autonomic plexus, peripheral glial cells, and interstitial cells (telocytes), where glial-derived S100B can desynchronize local calcium signaling and increase beat-to-beat interval variability (Bychkov et al., 2022).

In neural and other recurrent excitable networks, collective output depends not only on current input but also on internal state variables shaped by recent activity. This history dependence enables identical perturbations to yield distinct outputs and supports flexible, adaptive reconfiguration (Proekt et al., 2004; Nadim et al., 2008). By analogy, a similar mechanism in the SAN would allow recent network activity to govern pacemaker-cell transitions between distinct operational modes. For example, history dependence could determine which near-threshold cells remain silent versus which are recruited into pacemaking, or whether intrinsically slow-firing cells sustain rapid firing to maintain synchronous output during transient reductions in drive from faster pacemaker cells.

In isolated-cell studies, SAN cell heterogeneity spans a continuum from rhythmic firing to dysrhythmic firing to complete absence of action potentials (APs), a state described as dormancy (Kim et al., 2018; Tsutsui et al., 2018; Tsutsui et al., 2021; Louradour et al., 2022; Okamura et al., 2026). Dormant and slow-firing SAN cells, which reside near the transition between quiescence and spontaneous automaticity, are strong candidates for such history-dependent recruitment.

The central physiological question is therefore not simply how individual SAN cells oscillate, but how this heterogeneous population generates a coherent rhythm while retaining the flexibility to change rate and recruit reserve pacemaker elements. Computational models suggest that shifts in the balance between dormant and firing cell populations can substantially alter SAN tissue robustness, with dormant cells serving either as a recruitable pacemaker reserve or, when predominant, as a substrate for loss of automaticity (Maltsev et al., 2022a). If recent excitation leaves a near-threshold cell more likely to fire after the stimulus has ended, this transitional state could help recruit pacemaker reserve during changes in rate or autonomic drive and delay an immediate return to quiescence. This hysteresis provides a biophysical basis for *memory*, defined here as the persistence of an activity-induced functional state after the initiating stimulus has ended.

A related concept has been proposed at the organism level. Moen et al. analyzed lifelong ECG RR-interval time series in mice and argued that recurrent patterns of successive intervals imply memory within and among SAN pacemaker cells, whereas aging distorts these patterns as pacemaker-clock kinetics and synchronization deteriorate (Moen et al., 2022). They proposed that short-term memory could be encoded by the calcium charge of the sarcoplasmic reticulum (SR), with slower phosphorylation-dependent processes contributing over longer timescales. This framework links macroscopic rhythm dynamics to a specific intracellular state variable, but a direct mechanistic test at the level of individual SAN cells has been lacking.

The coupled-clock framework provides a plausible mechanism by which SR calcium loading could store recent activity. SAN-cell automaticity emerges from interactions between a surface-membrane voltage clock and an intracellular calcium clock (Maltsev and Lakatta, 2009; Lakatta et al., 2010). The calcium clock is manifested by rhythmic local calcium releases (LCRs) from the SR during diastolic depolarization. These releases activate inward Na/Ca exchange (NCX) current, accelerate late diastolic depolarization, and help bring the membrane to AP threshold. The timing and strength of LCRs depend on SR calcium loading and SERCA-dependent calcium-pumping kinetics (Vinogradova et al., 2010). SR calcium load is therefore not only a beat-to-beat regulator of cycle length (Yaniv et al., 2011), but also a candidate integrator of recent firing history. APs promote I_CaL_-mediated calcium entry. SERCA accumulates part of this calcium within the SR, and the resulting SR content influences the timing and probability of subsequent LCRs and APs.

Earlier observations hinted that such an intracellular state indeed exists and can outlast the electrical activity that created it: rhythmic LCRs persisted transiently when spontaneously beating rabbit SAN cells were acutely voltage clamped near the maximum diastolic potential (Vinogradova et al., 2004), demonstrating that calcium-clock activity established during spontaneous firing can continue briefly after AP generation is halted until cellular calcium, the substrate for oscillation, declines, presumably through NCX-mediated extrusion. During a recent investigation of stochastic resonance in SAN cells, we also observed that some dormant cells temporarily continued firing after electrical stimulation ended (Okamura et al., 2026). These observations suggested a memory-like post-stimulus state, but its incidence, quantitative properties, and underlying mechanism were not systematically characterized. Using pharmacological inhibition, separate and simultaneous V_m_/Ca recordings, and numerical model simulations, here we test the hypothesis that short-term memory in dormant and slow-firing SAN cells is linked to SERCA-dependent SR calcium loading.

## MATERIALS AND METHODS

### Animals and SAN-cell isolation

SAN cells were isolated from male New Zealand White rabbits as previously described (Vinogradova et al., 2000). Experimental protocols were approved by the Animal Care and Use Committee of the National Institutes of Health in accordance with NIH guidelines for the care and use of animals (protocol #457-LCS-2027). Rabbits (Charles River Laboratories, USA) weighing 2.8–3.2 kg were anesthetized with sodium pentobarbital (50–90 mg/kg). The heart was removed quickly and placed in a solution containing (in mM): 130 NaCl, 24 NaHCO_3_, 1.2 NaH_2_PO_4_, 1.0 MgCl_2_, 1.8 CaCl_2_, 4.0 KCl, and 5.6 glucose, equilibrated with 95% O_2_ / 5% CO_2_ (pH 7.4 at 35°C). The SAN region was cut into small strips (∼1.0 mm wide) perpendicular to the crista terminalis and excised. The final SAN preparation, consisting of SAN strips attached to a small portion of the crista terminalis, was washed twice in nominally calcium-free solution containing (in mM): 140 NaCl, 5.4 KCl, 0.5 MgCl_2_, 0.33 NaH_2_PO_4_, 5 HEPES, and 5.5 glucose (pH 6.9) and incubated on a shaker at 35°C for 30 min in the same solution supplemented with elastase type IV (0.6 mg/mL; Sigma Chemical Co.), collagenase type 2 (0.8 mg/mL; Worthington, NJ, USA), protease XIV (0.12 mg/mL; Sigma Chemical Co.), and 0.1% bovine serum albumin (Sigma Chemical Co.). The SAN preparation was then placed in modified Kraftbrühe (KB) solution containing (in mM): 70 potassium glutamate, 30 KCl, 10 KH_2_PO_4_, 1 MgCl_2_, 20 taurine, 10 glucose, 0.3 EGTA, and 10 HEPES (titrated to pH 7.4 with KOH), and kept at 4°C for 1 h in KB solution containing 50 mg/mL polyvinylpyrrolidone (PVP; Sigma Chemical Co.). Finally, cells were dispersed from the SAN preparation by gentle pipetting in KB solution and stored at 4°C. Data were obtained from 116 cells isolated from 35 rabbits. No cell selection, protocol order, or outcome assessment used randomization or blinding.

### Electrophysiology and calcium signal imaging

Membrane potential (V_m_) was recorded in freshly isolated SAN cells using the perforated-patch technique in current-clamp mode. Patch perforation was achieved with beta-escin (50 µM) in the pipette solution. The pipette solution contained, in mmol/L, 120 K-gluconate, 5 NaCl, 2 Mg-ATP, 5 HEPES, 20 KCl, and 3 Na_2_ATP, pH 7.2 with KOH. Axopatch 200B, DIGIDATA 1440, and pCLAMP software (Molecular Devices, USA) were used for data acquisition with a sampling interval of 0.1 ms.

In a subset of cells, V_m_ and intracellular calcium were recorded simultaneously. Calcium imaging was performed as previously described (Tsutsui et al., 2021). Cells were loaded with 5 μM Fluo-4 AM (Thermo Fisher Scientific, Invitrogen) for 20 min at room temperature before measurement. Calcium signals were imaged in 2D with a PCO.edge 4.2 camera (Excelitas PCO GmbH, Germany) with a 13.2-mm square sensor and 2048 × 2048 pixel resolution and pco.camware 4.14.0 acquisition software. Images were acquired at 100 frames/s, which required use of only part of the sensor (1280 × 1280 pixels). The recording camera was mounted on a Zeiss Axiovert 100 inverted microscope (Carl Zeiss, Inc., Germany) with a 40×/1.4 oil-immersion lens and a CoolLED pE-300-W fluorescence excitation light source (CoolLED Ltd., Andover, UK). Fluo-4 fluorescence was excited at 470/40 nm and emission was collected at 525/50 nm using Zeiss filter set 38 HE.

V_m_ was recorded either alone or simultaneously with calcium signals at 36 ± 0.1°C (500 μL chamber volume). Temperature was controlled by an Analog TC2BIP 2/3Ch bipolar temperature controller from CellMicroControls (Norfolk, VA, USA). This heated both the glass bottom of the perfusion chamber and the solution entering the chamber (via a pre-heater). The physiological (bathing) solution contained in mM: NaCl 140; KCl 5.4; MgCl_2_ 2; HEPES 5; CaCl_2_ 1.8; pH 7.3 (adjusted with NaOH). In order to perform simultaneous recording of calcium signals and membrane potential, we programmed the PCO camera software to generate a TTL signal when imaging started. This signal triggered V_m_ recording via pCLAMP software. Video recordings of intracellular calcium signals were analyzed using Fiji/ImageJ software (https://imagej.net/software/fiji/). Calcium signals were analyzed before stimulation, during stimulation, and during the 10-s post-stimulus window.

### Cell populations used in the study

Cells were classified by spontaneous AP firing frequency during a 10-s pre-stimulus baseline interval as previously described (Okamura et al., 2026): fast-firing cells, >2.5 Hz; moderate-firing cells, (1, 2.5] Hz; slow-firing cells, [0.1, 1] Hz; and dormant (no spontaneous APs, 0 Hz). The AP analysis was performed using our custom software (SANC-AP-analysis Repository). The firing frequency was evaluated as the reciprocal of the mean AP cycle length (1000 / average cycle length in ms); when only a single AP occurred during the 10-s interval, the frequency was assigned a value of 0.1 Hz. The present study focused on cells in dormant or slow-firing states before test stimulation. Firing cells were made dormant by applying a hyperpolarizing current to simulate electrotonic interactions with neighboring cells, such as the influence of other dormant cells (Bychkov et al., 2020; Fenske et al., 2020) or cells near the atrial tissue surrounding the SAN (Joyner and van Capelle, 1986; Boyett et al., 2000). To standardize the transition into the dormant state with hyperpolarizing current, the injected current was slowly adjusted for each individual cell until spontaneous AP firing slowed and then ceased. This holding current was then kept constant throughout all further perturbations.

### Stimulation protocols

Two types of stimulation were applied: cells were stimulated in current-clamp mode for 10 s using either sine-wave current or noise current (Okamura et al., 2026). Sine-wave stimulation current was delivered at 2, 3, or 4 Hz with amplitudes chosen individually for each SAN cell to ensure robust AP firing during stimulation. These frequencies were selected to fall within the physiological firing-frequency range of rabbit SAN cells. For each cell, the sine-wave frequency was selected to approximate the cell’s original firing frequency (measured before inducing dormancy), thereby promoting 1:1 capture (one AP per stimulus cycle) during stimulation.

The zero-mean noise current I_noise_ was generated as a sequence of random real numbers (using ) within a range of [-A, A] with an interval of 4 ms and with amplitudes and each value was held for 4 ms, as implemented. A chosen individually for each SAN cell to ensure robust AP firing during stimulation as previously reported (Okamura et al., 2026). The intrinsic membrane current I_m_ and injected noise current I_noise_ governed changes in V_m_: dV_m_/dt = -(I_m_ + I_noise_ + I_hold_)/C_m_, where C_m_ is cell membrane capacitance in the tested models and in real cells and I_hold_ is the constant holding current (positive current generates hyperpolarization).

### Definition of memory

Memory was defined operationally as a post-stimulus change in firing behavior that persisted after the external (sine-wave or noise) stimulus was terminated. For dormant cells, memory was defined as at least two spontaneous APs during the 10-s post-stimulus window. For slow-firing cells, memory was defined as acceleration of spontaneous firing to >1 Hz during the 10-s post-stimulus window.

### Experiments with SERCA inhibition

To test whether SERCA-dependent SR calcium loading is required for memory, cells that had exhibited memory were re-tested approximately 3 minutes after their exposure to 5 µM cyclopiazonic acid (CPA, Sigma-Aldrich, catalog no. C1530), a concentration chosen to selectively inhibit SERCA calcium pumping without directly abolishing surface-membrane excitability (Vinogradova et al., 2010). Cells in which 1:1 capture could not be achieved under CPA were excluded from the paired analysis of post-stimulus memory. Based on this criterion, 8 of the 10 tested cells were included in the final analysis.

### Numerical model simulations

We used our previously published model (Maltsev et al., 2022b) of a rabbit SAN cell with individual sub-membrane calcium release units (CRUs) available in CRU-based-SANC-model Repository. Dormant SAN cells were simulated using two approaches: 1) I_CaL_ conductance (g_CaL_) of 0.464 nS/pF in the original model was decreased to 0.2784 nS/pF and fixed during simulations; 2) a constant 5 pA hyperpolarizing current was added to the net current, while g_CaL_ was kept at its original value of 0.464 nS/pF. CRUs were distributed randomly with a uniform spatial distribution and the fraction of Cav1.3 channels was set to zero (the role of these channels was studied in common pool models). Different random seeds were used to generate CRU spatial distributions and stochastic calcium release.

We simulated simultaneous time courses of V_m_ and network SR free calcium concentration (Ca_NSR_), which was not measured experimentally in this study. During simulations, at each output time point (0.75 ms intervals), Ca_NSR_ was calculated as the spatially averaged local network SR calcium concentration, determined as the mean value of the two-dimensional array ArRingFSR in the model code. To test the role of the SR in memory, we performed a sensitivity analysis varying the initial value of free calcium concentration (Ca_SR0_) that was assigned to the network and junctional SR compartments in each simulation before the model run (parameters Initial_Ca_fSR and Initial_Ca_jSR in the model, respectively). In each simulation, calsequestrin calcium buffering in the junctional SR was equilibrated with Ca_SR0_.

We further performed an extended numerical investigation of the memory mechanisms using the common-pool models of the rabbit SAN cell (Maltsev and Lakatta, 2009; Okamura et al., 2026), their reduced variants (Maltsev and Lakatta, 2013), and arrays of electrically coupled SAN cells (Maltsev et al., 2022a) (available in SANC-Memory Repository).

### Statistics

Continuous variables are reported as mean ± SEM unless otherwise indicated. Categorical variables are reported as counts and percentages with 95% confidence intervals (CI) calculated using the Wilson score method. Statistical analyses were performed using R version 4.4.1 (R Foundation for Statistical Computing, Vienna, Austria). CPA responses are reported descriptively as paired observations in cells that exhibited memory under control conditions and retained 1:1 stimulus capture during CPA exposure. Cross-correlation analyses were performed using the Clampfit program (Molecular Devices, USA), with “Series 1” using the calcium signal and “Series 2” using V_m_. Prior to analysis, the calcium signal was resampled to match the 0.1 ms sampling interval of V_m_ via linear interpolation between image frames.

### Supplemental-material overview

Movie S1 illustrates the effect of network SR volume on post-stimulus firing. Movie S2 illustrates the contribution of previously dormant cells to firing during local cholinergic inhibition.

## RESULTS

### SAN cells exhibit short-term history-dependent automaticity after brief stimulation

We first tested whether SAN cells placed near the boundary between quiescence and automaticity could retain a firing-permissive state after stimulation was removed. Cells were classified as dormant if they fired no spontaneous APs during the pre-stimulus baseline, and as slow-firing if their baseline firing rate was within [0.1, 1] Hz. After a state-setting ramp protocol established the desired baseline state, cells were stimulated for 10 s with either sine-wave or noise current and then observed for a 10-s post-stimulus interval without test stimulation.

### Dormant SAN cells can be recruited to fire and can retain post-stimulus automaticity

During sine-wave and noise current stimulation, many dormant cells were able to generate APs. Representative dormant-cell recordings are shown in Figure 1A, B. In a subset of these cells, AP firing continued after the stimulus ended. This post-stimulus activity met our operational definition of memory when at least two spontaneous APs occurred within the 10-s post-stimulus window.

**Figure 1.**
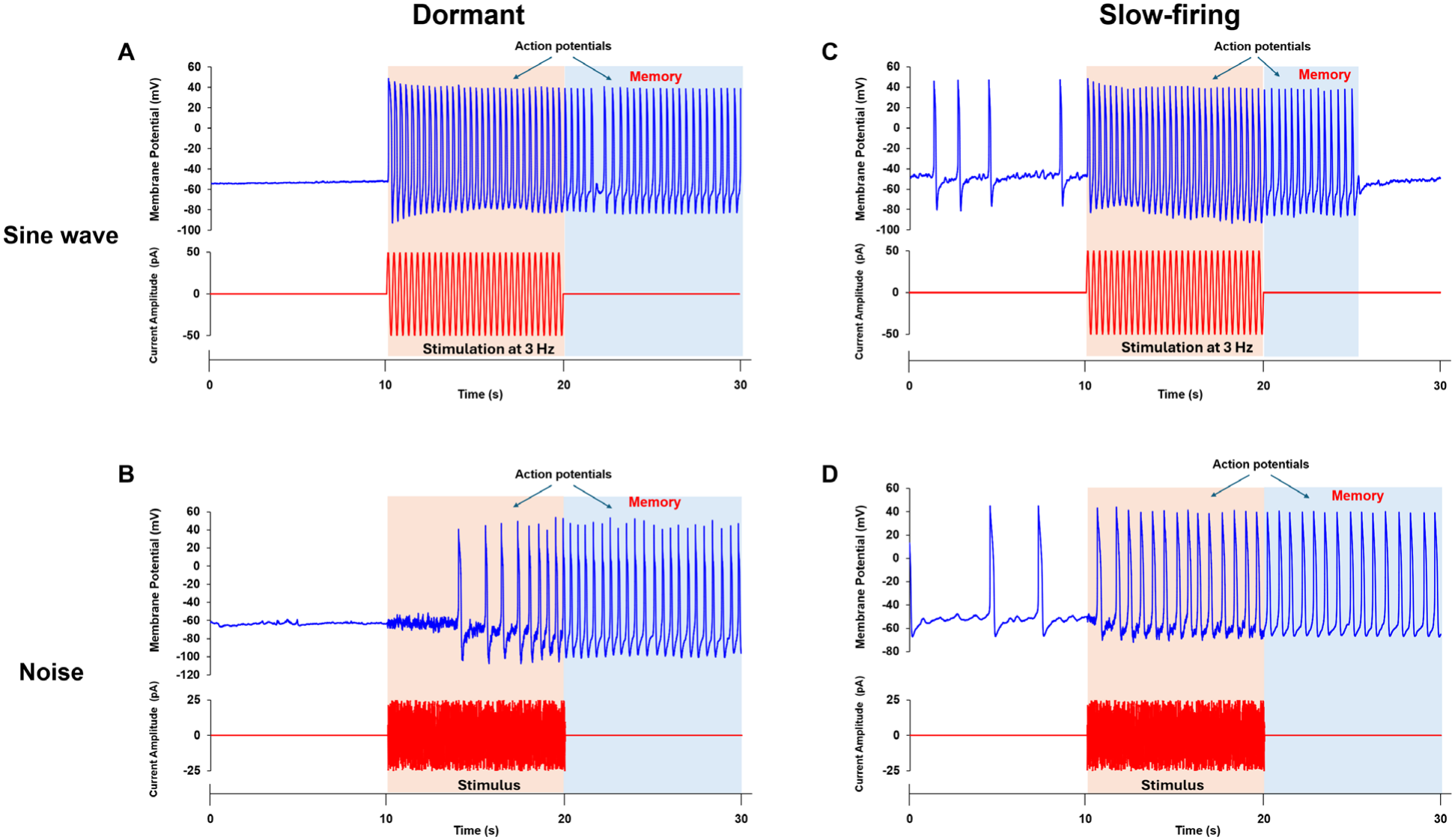
Brief stimulation induces post-stimulus memory in dormant and slow-firing SAN cells. (A and B) Representative dormant-state SAN cells. The cell fired no spontaneous APs before stimulation, fired APs during sine-wave stimulation, and continued to fire APs after the stimulus ended in panel A. Similarly, another dormant-state SAN cell fired APs during noise stimulation and continued to fire APs after stimulation in panel B. (C and D) Representative slow-firing SAN cells. The cell in panel C was slow firing before stimulation and showed an increased firing rate after sine-wave stimulation ended. In panel D, the firing rate of the cell increased after noise stimulation ended. Orange shaded regions indicate stimulation and blue shaded regions indicate memory.

Sine-wave stimulation induced memory in 19 of 29 dormant cells (65.5%; 95% CI, 47.3-80.1%), and noise-current stimulation induced memory in 13 of 55 dormant cells (23.6%; 95% CI, 14.4-36.3%, Figure 2A). Figures 2C and 2D show the distributions of post-stimulus firing rates. The average firing rate of dormant cells that exhibited memory was 2.08 ± 0.21 Hz after sine-wave stimulation ended, and 1.10 ± 0.15 Hz after noise ended.

**Figure 2.**
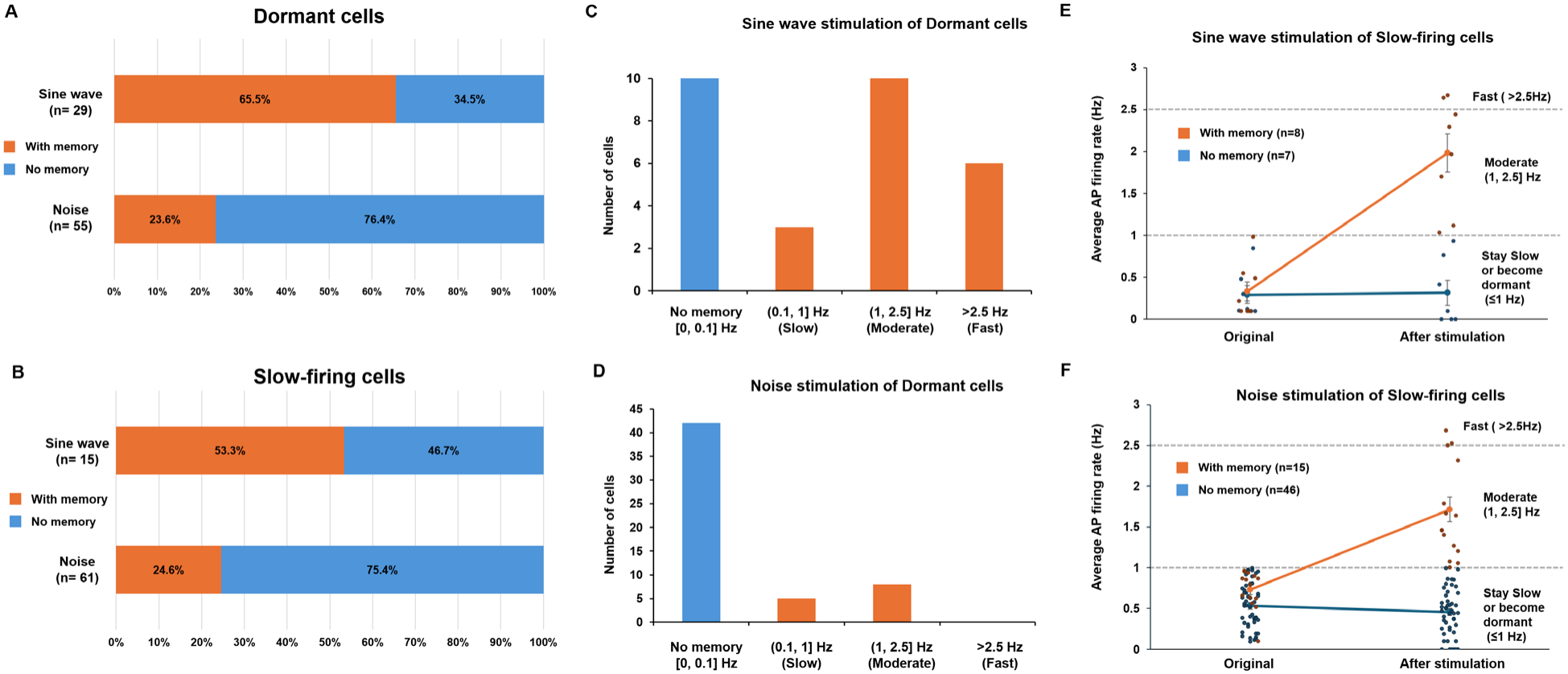
Population responses of dormant and slow-firing SAN cells to sine-wave and noise current stimulation. Dormant cell memory was defined as at least two spontaneous APs during the 10-s post-stimulus window. Slow-firing cell memory was defined as post-stimulus firing >1 Hz. (A and B) The percentage of cells that exhibited the memory phenomenon in each cell type. (C and D) Distributions of post-stimulus firing rates in cells that were dormant at baseline, following sine-wave (C) or noise (D) stimulation. Blue bars show the number of cells that showed no memory even after the stimulus. Orange bars show the number of cells with memory in each post-stimulus firing-rate category. Note: dormant cells that exhibited only one post-stimulus AP were classified as having no memory and were excluded from the post-stimulus slow-firing category. Data are presented as the absolute number of cells in each category. (E and F) Changes in firing rate before (Original) and after stimulation in baseline slow-firing cells [0.1, 1] Hz for (E) sine-wave stimulation (n = 8 with memory, n = 7 no memory) and (F) noise stimulation (n = 15 with memory, n = 46 no memory). Individual dots represent single cells, and lines with error bars show group means (±SEM) connecting Original and After stimulation for cells exhibiting memory (orange) and not exhibiting memory (blue).

### Slow-firing SAN cells accelerate after stimulation

We next tested whether slow-firing cells exhibit memory as acceleration of spontaneous automaticity. Slow-firing cells were defined by a baseline firing rate within [0.1,1] Hz. After stimulation, memory was defined as a post-stimulus firing rate >1 Hz during the 10-s observation window.

Sine-wave stimulation induced memory in 8 of 15 slow-firing cells (53.3%; 95% CI, 30.1-75.2%). Noise-current stimulation induced memory in 15 of 61 slow-firing cells (24.6%; 95% CI, 15.5-36.7%, Figure 2B). Representative slow-firing-cell recordings are shown in Figure 1C, D. In these examples, the cells fired slowly before stimulation and then fired at a higher rate after the stimulus ended. In cells exhibiting memory after sine-wave stimulation, firing rate increased from 0.33 ± 0.11 to 1.98 ± 0.23 Hz (Figure 2E). Similarly, after noise cessation, their firing rate increased from 0.73 ± 0.06 to 1.71 ± 0.15 Hz (Figure 2F).

### SERCA inhibition abolishes memory despite preserved stimulus-driven AP firing

We next examined the contribution of SERCA-dependent SR calcium cycling to post-stimulus memory in dormant cells. Ten cells that had exhibited memory under control conditions were exposed to 5 µM CPA, a SERCA inhibitor, and then re-tested with sine-wave stimulation. After approximately 3 minutes of CPA exposure, eight cells continued to fire once per stimulus cycle. The remaining two cells did not maintain 1:1 stimulus capture under CPA and were excluded from the paired comparison.

Post-stimulus memory was lost in all eight cells that retained 1:1 stimulus capture during CPA exposure (8/8; Figure 3B). None met the criterion of at least two post-stimulus APs; a single post-stimulus AP was not classified as memory. Thus, stimulus-driven AP firing persisted in these cells despite the loss of repeated post-stimulus firing.

**Figure 3.**
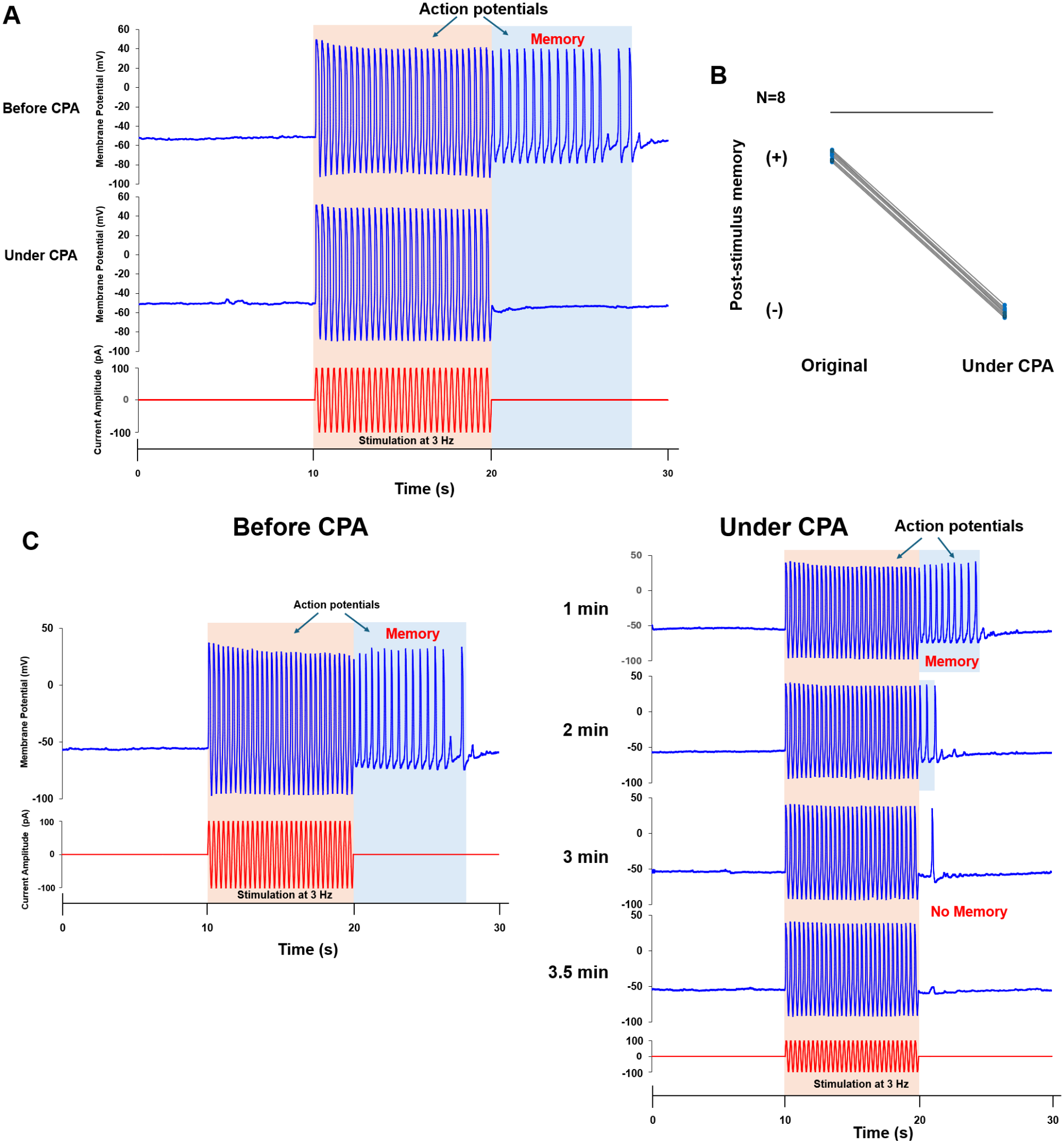
Loss of post-stimulus memory during CPA exposure despite preserved stimulus-driven AP firing. (A) Representative paired recording from a SAN cell before and under CPA. Before CPA, sine-wave stimulation (100 pA, 3 Hz) induced AP firing during stimulation followed by spontaneous post-stimulus APs. Under CPA (5 µM), the cell could still be driven to fire during stimulation, but post-stimulus APs were abolished and the cell returned to quiescence. (B) Paired memory status before and during CPA exposure in the eight cells that retained 1:1 stimulus capture. All eight exhibited memory under control conditions and failed to meet the memory criterion during CPA exposure. Two additional cells were excluded because 1:1 stimulus capture could not be achieved under CPA. Each line represents one cell. (C) A representative example of memory loss under CPA. Consecutive recordings in the same cell show 14 post-stimulus APs before CPA and 9, 3, 1, and 0 APs at 1, 2, 3, and 3.5 min of CPA exposure, respectively. Memory (defined as ≥2 post-stimulus APs) progressively weakened at 1 and 2 min and was abolished at 3 min, with all post-stimulus firing absent at 3.5 min.

A representative paired recording is shown in Figure 3A, and the paired population summary is shown in Figure 3B. Post-stimulus AP firing decreased progressively within a few minutes of CPA exposure (Figure 3C). Memory was lost when fewer than two APs remained, and post-stimulus firing was absent at 3.5 min in the representative cell.

### Simultaneous V_m_/Ca recordings support a calcium-dependent memory state

The CPA experiments showed that SERCA function is required for memory but did not directly show how calcium signals evolve during and after stimulation. To address this, we performed simultaneous V_m_ and intracellular calcium recordings in three cells that exhibited memory after stimulation (Figure 4, top panels). These recordings showed that intracellular calcium signals increased during stimulation and remained elevated and aligned temporally with post-stimulus AP firing. This pattern supports the interpretation that stimulation leaves the cell in a transient calcium-loaded state that can promote continued AP generation after the external current is removed. Further cross-correlation analysis in these cells demonstrated that calcium and V_m_ signals remained strongly correlated during and after stimulation (blue and red curves, respectively; Figure 4, bottom panels), with broadly similar correlation profiles.

**Figure 4.**
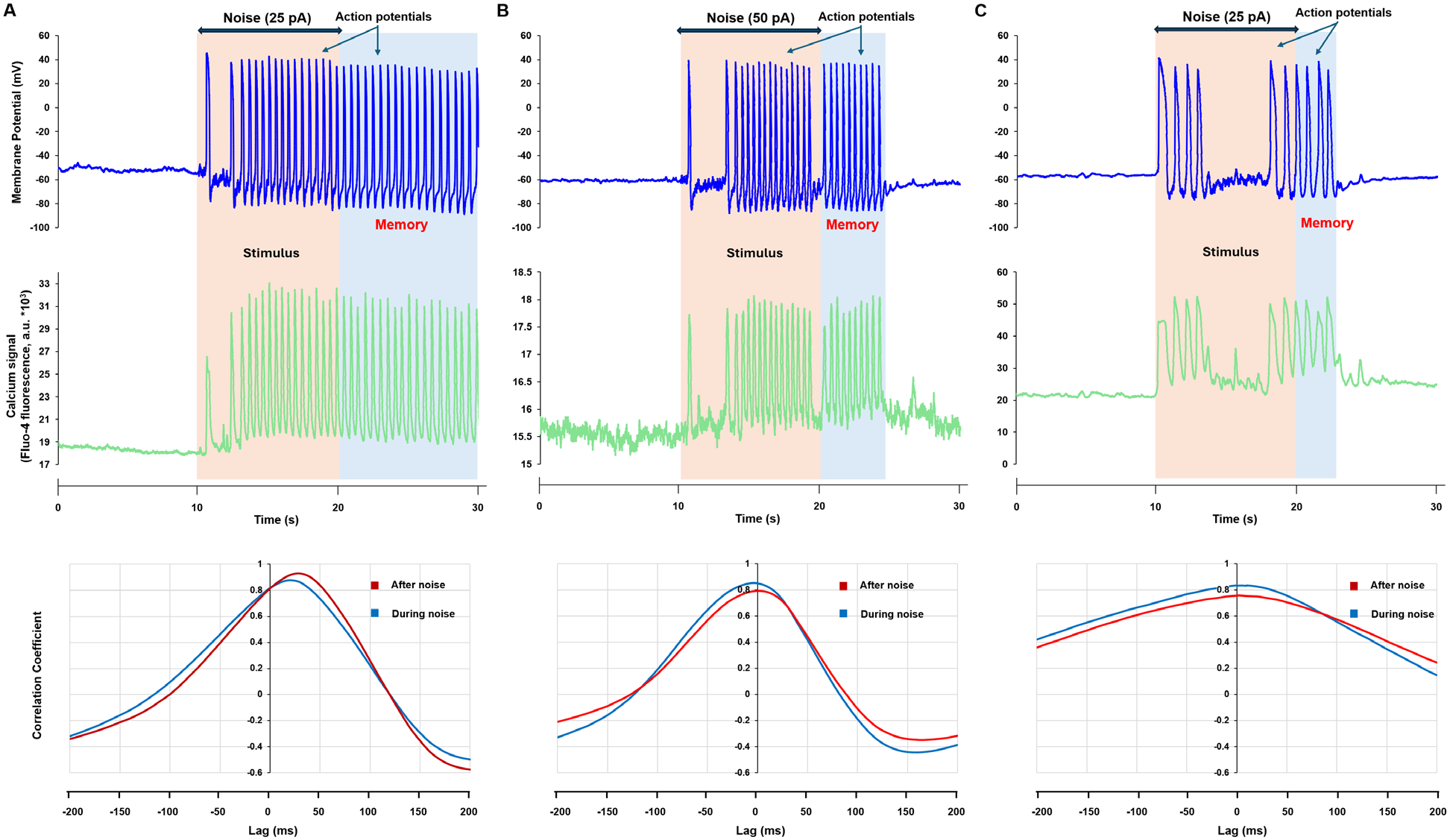
Simultaneous V_m_ and calcium recordings during memory induction. (A-C) Representative simultaneous recordings of V_m_ (blue) and intracellular calcium (green) in cells exhibiting memory (top panels). Calcium signals increased during noise application (orange shading) and remained elevated during early post-stimulus AP firing (blue shading). Corresponding cross-correlation functions (below each recording) between V_m_ and calcium signals are shown for periods during noise application (blue curves) and after noise application (red curves).

### Numerical simulations provide further insight into short-term memory

Starting from an initial SR free calcium concentration (Ca_SR0_) of 1 mM, our dormant cell model fired transiently before entering dormancy as SR calcium content decreased. A memory-inducing stimulus restored AP firing and progressively reloaded the SR with calcium (Figure 5A). Upon stimulus termination, the cell continued firing before returning to dormancy as SR calcium was depleted again.

**Figure 5.**
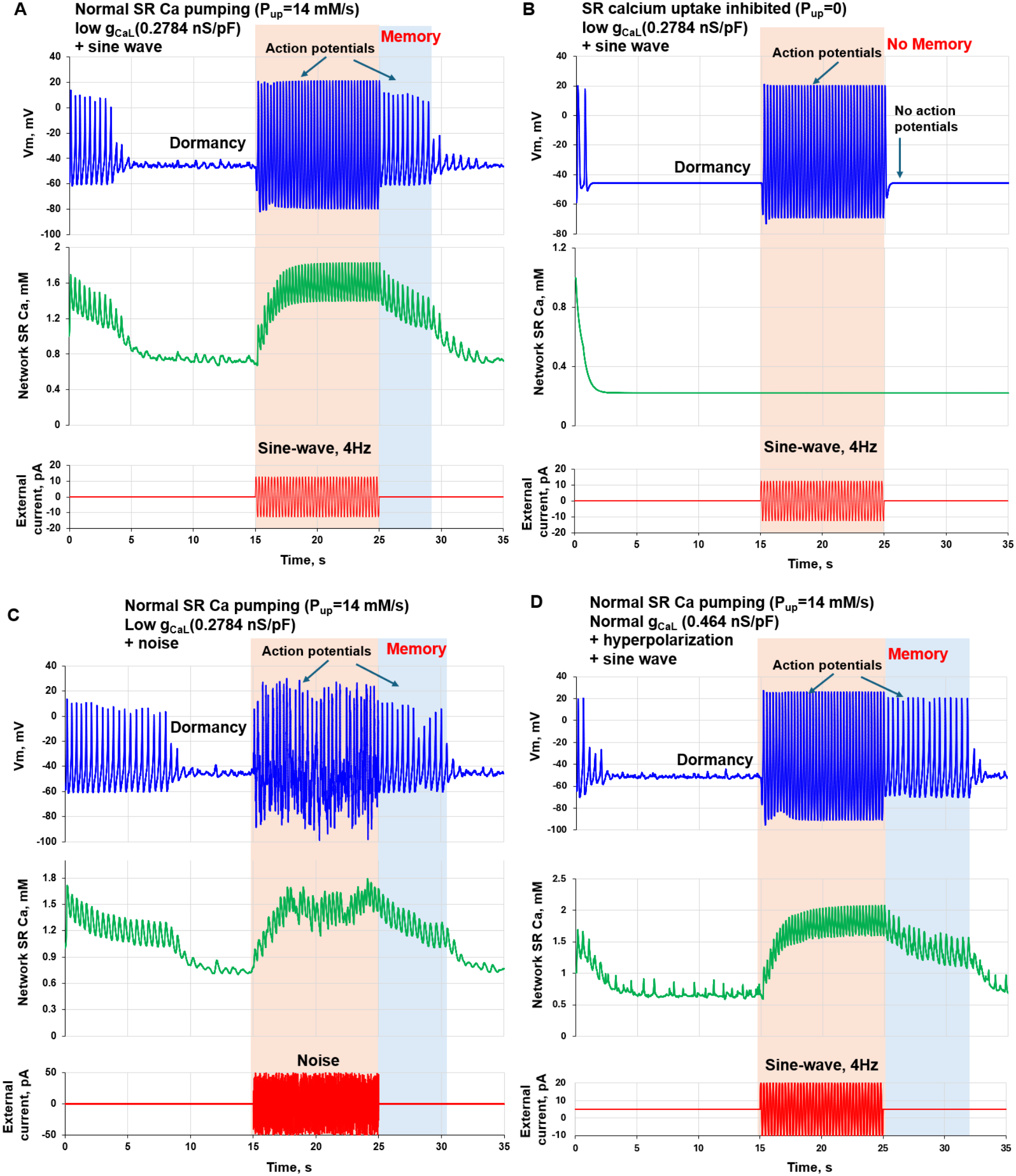
Numerical simulation of SR-dependent memory. (A) AP firing (blue) was induced by a sine-wave current stimulus (red, pink shading) in a dormant SAN cell model with low I_CaL_ conductance (g_CaL_). During stimulation the space-averaged network SR free calcium concentration (Ca_NSR_, green) increased and reached a steady-state level after about 5 s. Following stimulus cessation, AP firing (labeled “memory”, blue shading) persisted transiently before ceasing as Ca_NSR_ declined back to its pre-stimulus level. (B) Sine-wave stimulation alone without SR calcium pumping (P_up_ was fixed to 0) was insufficient for the dormant cell model to establish memory, i.e., no APs fired after stimulation ended. (C, D) The memory effect is also present in a simulation with noise-current stimulation and in a dormant cell model with normal (original) g_CaL_ but subjected to hyperpolarizing current (5 pA) with sine-wave stimulation.

The model simulation therefore provides a mechanistic explanation for the experimental memory phenotype: APs evoked by stimulation promote calcium influx carried by I_CaL_. This increases cell calcium available for SR calcium pumping, and SR calcium load increases with each beat, reaching a steady-state level that temporarily supports synchronized LCR generation and the associated critical contribution of NCX to diastolic depolarization after the stimulus is removed.

When SR calcium uptake was inhibited in the model, stimulus-driven APs could still be evoked, but post-stimulus memory was lost (Figure 5B), similar to our experimental results (Figure 3). Consistent with the experimental results, the model also reproduced the memory effect with noise stimulation and in hyperpolarization-induced dormant cells (with a higher g_CaL_ = 0.464 nS/pF, as in the original model) (Figure 5C, D).

To gain further insight into SR-linked memory mechanisms and test whether the memory effect is independent of how SR calcium loading is achieved, we performed additional simulations without stimulation, varying only the initial SR free calcium concentration (Ca_SR0_) (Figure 6). Although the number of spontaneous APs varied substantially across runs, reflecting the stochastic nature of LCRs and distinct spatial realizations of CRUs, AP firing activity increased markedly with higher initial SR calcium loads rising from approximately 0.5 mM before saturating above 1.5 mM (Figure 6A, B).

**Figure 6.**
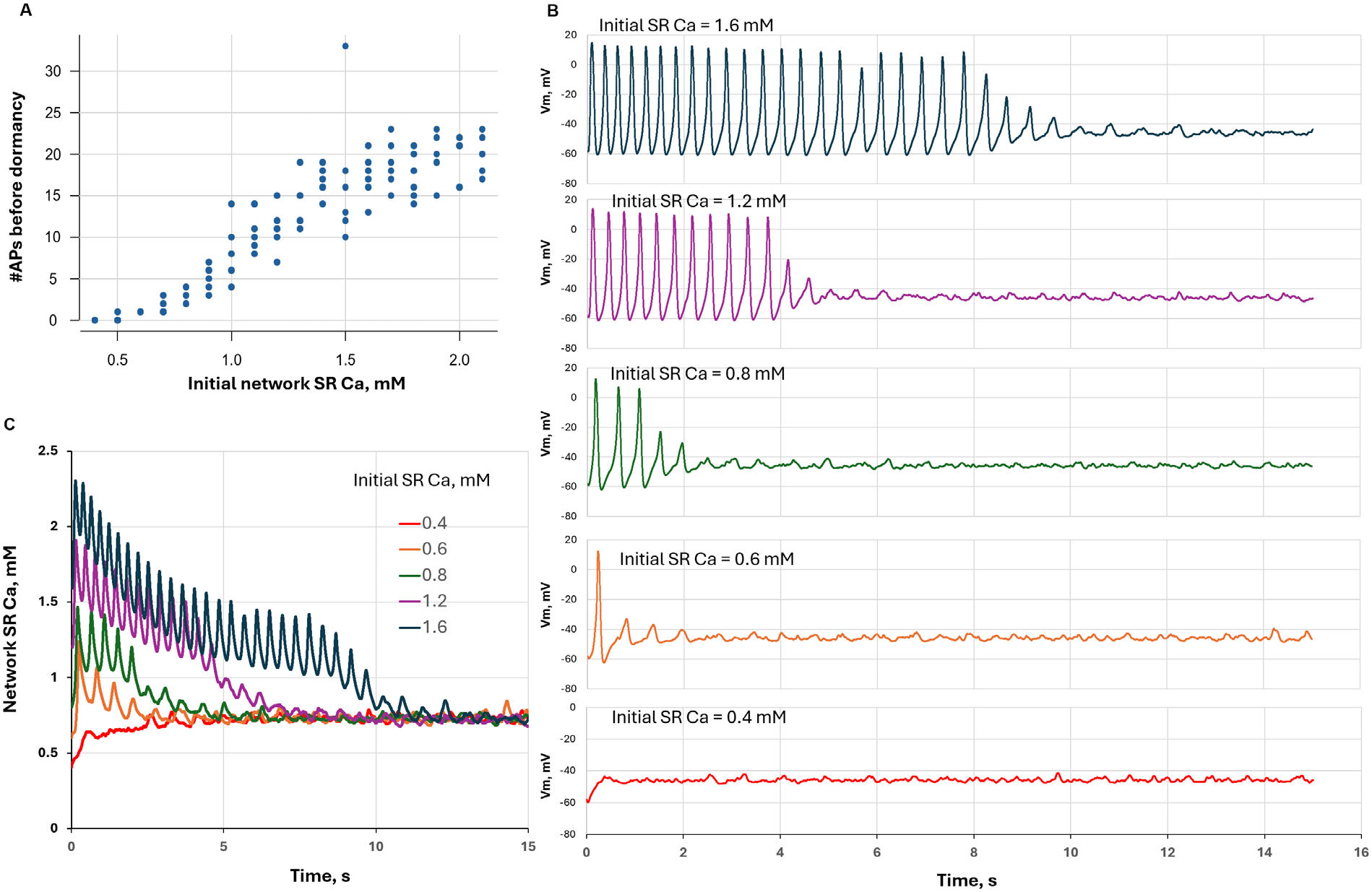
The SR calcium load determines the number of beats before reaching dormancy. (A) Relationship between the number of APs before dormancy and the initial free SR calcium concentration (Ca_SR0_), which was varied from 0.4 mM to 2.1 mM in 0.1 mM increments across 108 15-s simulations (6 at each Ca_SR0_ level). AP firing ceased for every run. (B) Representative examples of the simulations shown in panel A. AP firing lasts longer with higher Ca_SR0_ (indicated in each trace). (C) Network SR calcium dynamics in simulations shown in panel B. Simulations were performed in a dormant cell model with g_CaL_ reduced to 0.2784 nS/pF.

In the representative simulations shown in Figure 6B, AP firing ceased as the free calcium concentration in the network SR declined to approximately 1 mM (Figure 6C). Within each AP cycle, SR calcium oscillates due to periodic SERCA calcium pumping (that increases with each AP-induced calcium transient). Because I_CaL_ conductance (g_CaL_) was set relatively low in the dormant cell model (0.2784 nS/pF vs. 0.464 nS/pF in our original model (Maltsev et al., 2022b)), I_CaL_-mediated calcium influx during each AP was insufficient to fully replenish SR calcium to its preceding level, causing the diastolic SR calcium nadir to decline progressively with every beat. With a higher initial SR calcium load, the cell fired more APs before returning to quiescence.

### Post-stimulus firing in common-pool models of rabbit SAN cells

We next tested whether memory could be reproduced in a simpler common-pool model where calcium is released into a shared subsarcolemmal space. This approach serves a dual purpose: (i) it tests whether a reduced set of membrane currents coupled to intracellular calcium cycling is sufficient to support memory, and (ii) its reduced computational cost allows systematic exploration across a broad parameter space and various interventions. To determine how membrane currents affected the occurrence of memory, we compared three variants of the Maltsev–Lakatta model (Maltsev and Lakatta, 2009). We started with the full set of membrane currents. We then omitted the background sodium and calcium currents (I_bNa_ and I_bCa_) and the sustained inward current (I_st_), whose molecular identities remain uncertain. Finally, we retained only the L-type calcium current (I_CaL_), the rapid delayed rectifier K current (I_Kr_), the Na/Ca exchange current (I_NCX_), and intracellular calcium cycling (Maltsev and Lakatta, 2013). In this four-component model, I_CaL_ supplies calcium during the AP, I_Kr_ repolarizes the membrane, and I_NCX_ links SR calcium release to diastolic depolarization. We used the same equations for intracellular calcium cycling in all three models.

We varied the maximal conductances of I_CaL_ and I_Kr_ (g_CaL_ and g_Kr_), maximal NCX current, and maximal SR calcium uptake rate (P_up_) independently from 20 to 200% of their reference values in increments of 20%. The respective reference values were 0.464 nS/pF, 0.08114 nS/pF, 187.5 pA/pF, and 12 mM/s. Thus, we tested the same 10,000 combinations in each model. We fixed intracellular Na and K concentrations and initially set free calcium in both SR compartments to 1 mM, with calsequestrin binding at equilibrium.

Following 5 s of equilibration we recorded V_m_ for 30 s without stimulation. For each cell in which V_m_ remained below 0 mV, we repeated the simulation from the state attained 10 s into this recording. We applied the same sine-wave current for 10 s to every eligible dormant model cell (4 Hz, 20 pA peak, first half-cycle inward). One-to-one stimulus capture was not required. The survey assessed recruitment and post-stimulus memory under this standardized external input, including differences in stimulus capture and the resulting calcium dynamics. We identified APs by upward crossings of 0 mV separated by at least 100 ms. As in the experiments, a dormant cell that fired during stimulation exhibited memory if it generated at least two APs during the subsequent 10 s.

Many dormant cells fired during stimulation in each of the three models (Figure 7A–C). Far fewer continued firing repeatedly after stimulation ceased (Figure 7D–F). In the full model, all 69 cells exhibiting memory had g_CaL_ between 60 and 100% of control. After omission of I_bNa_, I_bCa_, and I_st_, 399 cells exhibited memory, some at twice the reference g_CaL_. In the four-component model, 219 cells exhibited memory over the entire range of g_CaL_ tested (Table 1). Thus, stimulation could elicit memory even when the model did not simulate individual calcium release sites.

**Figure 7.**
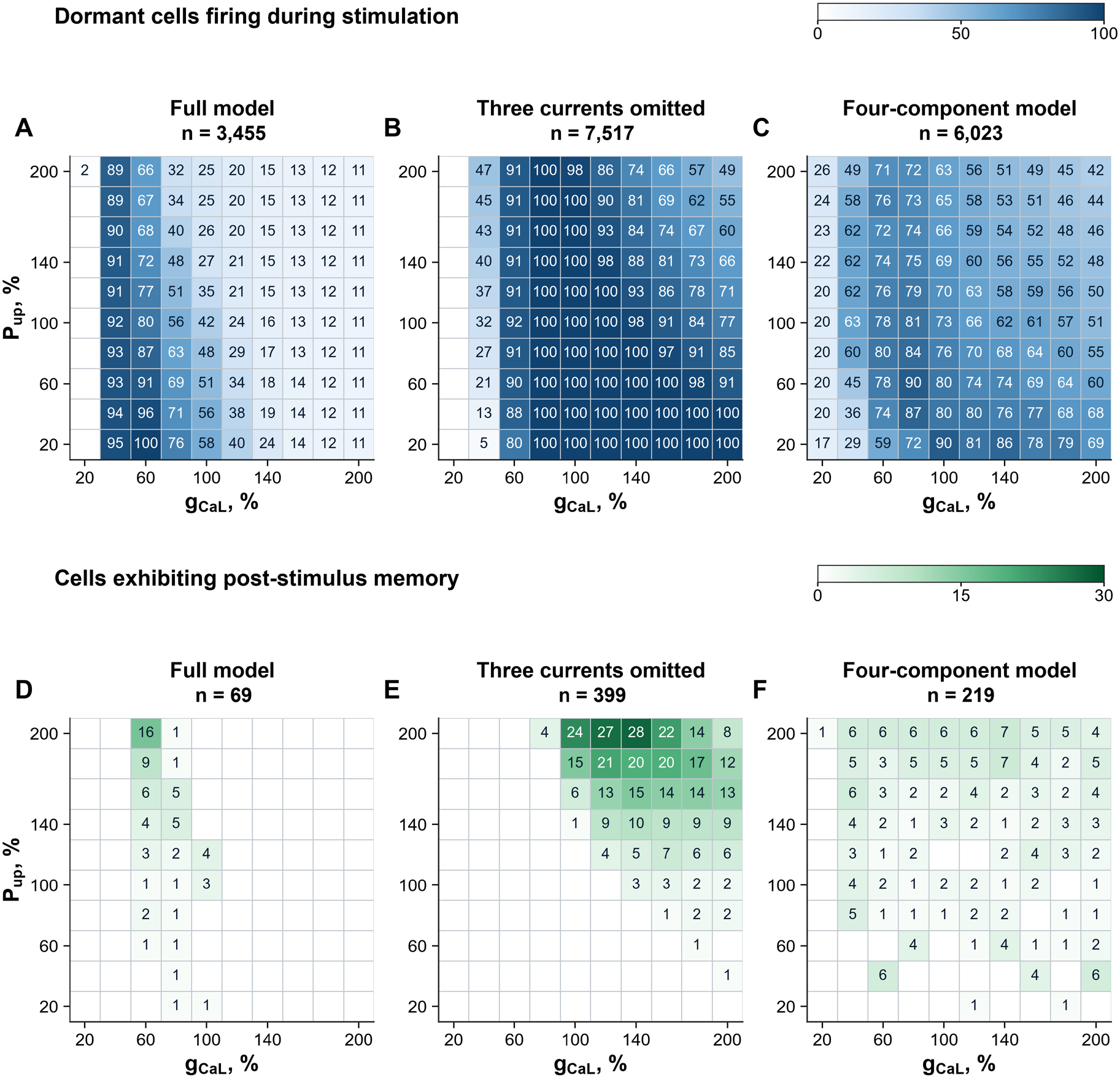
Dependence of post-stimulus firing on L-type calcium conductance and SR calcium uptake. Each square represents 100 combinations of g_Kr_ and maximal NCX current at the indicated g_CaL_ and P_up_. Numbers indicate how many cells were dormant and fired during stimulation (A–C) and how many of these exhibited memory (D–F). Blank squares indicate zero. The scales differ between rows. The full model (A, D), the model lacking I_bNa_, I_bCa_, and I_st_ (B, E), and the four-component model (C, F) were stimulated at 4 Hz for 10 s. Values above the maps are totals for each model.

**Table 1.** Post-stimulus firing and numerical controls in three common-pool models.

| **Parameter sets** | **Four-component** | **Without three currents** | **Full model** |
|---|---|---|---|
| Tested | 10,000 | 10,000 | 10,000 |
| Dormant in the control simulation | 7,324 | 9,311 | 4,536 |
| Valid runs during and after stimulation | 6,735 | 9,311 | 4,536 |
| ≥1 AP during stimulation | 6,023 | 7,517 | 3,455 |
| **≥2 APs after stimulation (memory)** | **219** | **399** | **69** |
| ≥2 APs after the first 250 ms | 205 | 356 | 54 |
| ≥2 APs after the first second | 156 | 303 | 32 |
| Transient responses | 121 | 93 | 26 |
| One AP per stimulus cycle | 10 | 2 | 63 |
| Control voltage below −20 mV | 217 | 399 | 53 |
| Memory confirmed with LSODA | 218 | 398 | 69 |
| After junctional SR reset | 153 | 364 | 61 |
| With SR pumping inhibited | 1 | 0 | 7 |

Entries are numbers of parameter sets tested at 4 Hz. The model without three currents lacks I<sub>bNa</sub>, I<sub>bCa</sub>, and I<sub>st</sub>. Rows below the memory row refer to cells exhibiting memory. Transient responses included ≥2 APs after 250 ms, ≥1 after 1 s, and none in the last 2 s of the 10-s observation. The last two rows count cells firing ≥2 APs after the indicated intervention.

We then added I_bNa_, I_bCa_, or I_st_ separately to the same 219 four-component cells exhibiting memory. With I_bNa_ at its full conductance, only 31 cells remained dormant and fired during stimulation. None of the 31 exhibited memory. With I_st_, only two cells remained dormant and neither exhibited memory. With I_bCa_, two of the four cells that remained dormant exhibited memory. Thus, an inward current could preclude a test of memory simply by restoring spontaneous firing before stimulation (SANC-Memory Repository).

Maximal L-type calcium conductance density, g_CaL_, influences cell excitability, automaticity, and SR calcium loading. Physiologically, I_CaL_ is regulated by phosphorylation and calcium-dependent inactivation. To illustrate how a reduction in g_CaL_ could induce dormancy while preserving the capacity for memory, we selected model cells that exhibited memory at reduced gCaL and fired regularly at the reference gCaL of 0.464 nS/pF. We then reduced g_CaL_ to the value used in the search and followed each cell for 30 s before stimulating it (Figure 8A–C). Of the 66 four-component cells meeting these criteria, 52 became dormant and 51 exhibited memory following 4-Hz stimulation. Both cells in the model lacking three currents and 51 of 61 cells in the full model became dormant and exhibited memory. The four-component cell in Figure 8A fired only once every two stimulus cycles. When we selected the frequency closest to each cell’s original firing rate (2, 3, or 4 Hz, 20 pA), all 52 dormant four-component cells fired one AP per cycle and 51 exhibited memory. Thus, reducing maximal L-type calcium conductance (e.g. by cytosolic calcium, lower channel expression, etc.) can move these model cells from spontaneous firing to dormancy without eliminating their capacity for stimulus-induced memory.

**Figure 8.**
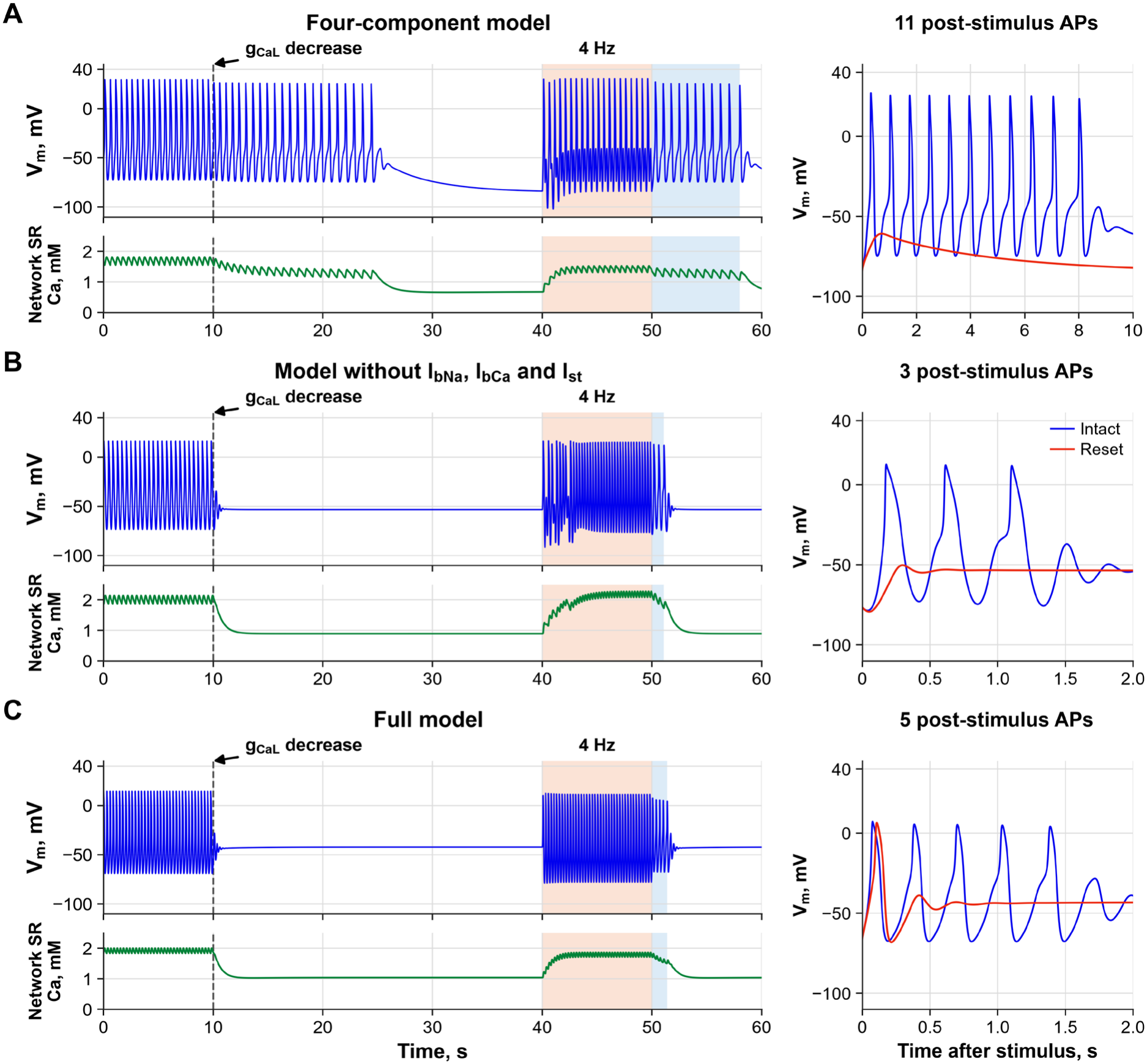
Post-stimulus memory following induction of dormancy in three common-pool SAN cell models. (A–C) Time courses of V_m_ (blue) and Ca_NSR_ (green) in spontaneously firing cells in which g_CaL_ was reduced at 10 s (arrow and dashed line). The last 10 s of the spontaneous firing period are shown. A 4-Hz sine-wave current (20 pA peak) was applied from 40 to 50 s (orange shading). Blue shading denotes the period of post-stimulus firing. Panels on the right show V_m_ after stimulation with Ca_NSR_ unchanged (blue) or restored to its unstimulated value (red). Note the different time scales. Values of g_CaL_, g_Kr_, maximal NCX current, and P_up_, expressed as percentages of the original values, were 80, 80, 120, and 120 in A, 80, 20, 180, and 200 in B, and 60, 140, 140, and 160 in C. Among cells meeting the transient response and reference firing criteria, we selected examples with pre-stimulus V_m_ between −95 and −35 mV and the smallest sum of squared logarithmic deviations from 60% g_CaL_ and the reference values of the other three parameters.

### Post-stimulus firing in cells rendered dormant by hyperpolarization

In our experiments we induced dormancy by hyperpolarizing the cell. We therefore used the 61 full-model cells selected for regular firing at the reference conductance and memory at reduced conductance (Figure 8). We maintained g_CaL_ at 0.464 nS/pF and applied a constant outward current of 5 or 10 pA. We first kept the holding current constant during and after stimulation, as in the experiments. To elicit one AP per cycle, we stimulated the cells at 3 Hz, close to the spontaneous firing rate of the original model.

For comparison, we also repeated the simulations in Figure 8 at 3 Hz. In each case we allowed 20 s for equilibration, recorded a 10-s baseline and followed the cell for another 20 s with or without a 10-s sine-wave current (20 pA peak). The four-component cell that had fired 20 APs during 40 cycles at 4 Hz now fired once per cycle. The 30 evoked APs were followed by 17 APs in 10 s (Figure 9A). In the full model with reduced g_CaL_, the same 47 of 51 dormant cells fired once per cycle at both frequencies. All 51 cells exhibited memory at 4 Hz compared with 38 at 3 Hz (Table 2).

**Figure 9.**
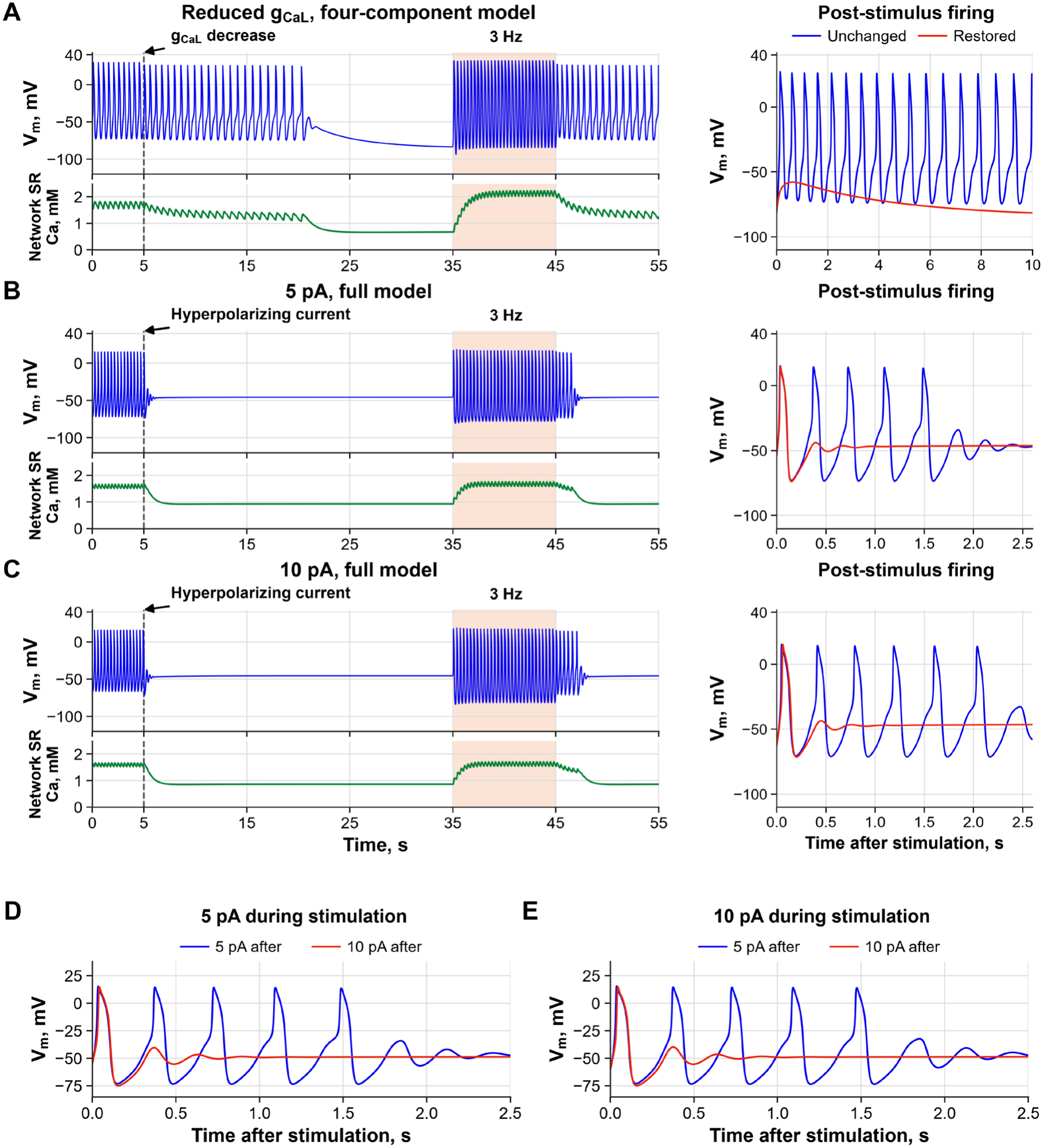
Firing after 3-Hz stimulation in cells rendered dormant by reducing I_CaL_ or by hyperpolarization. At 5 s (arrows and dashed lines), we reduced g_CaL_ in the four-component model (A, same cell as in Figure 8A) or injected a constant outward current in two full-model cells (B, 5 pA, set 3876, and C, 10 pA, set 2575). In B and C, g_CaL_ was 0.464 nS/pF and maximal NCX current was 160% of control. The respective values of g_Kr_ were 180 and 120% of control, and P_up_ was 16.8 and 14.4 mM/s. Orange shading indicates sine-wave stimulation. Left, V_m_ (blue) and Ca_NSR_ (green). Right, V_m_ with Ca_NSR_ unchanged (blue) or restored to its unstimulated value (red) at stimulus cessation. (D, E) Same cell as in B. At time zero we stopped the sine wave. (D) Increasing the holding current from 5 to 10 pA at that instant suppressed repeated firing after the SR had already accumulated calcium. (E) After stimulation with a 10 pA holding current, only one AP followed at 10 pA. Reducing the current to 5 pA revealed that the cell had acquired the ability to fire repeatedly. Traces were obtained at a time step of 0.005 ms.

**Table 2.** Post-stimulus firing at 3 Hz following reduction of g_CaL_ or tonic hyperpolarization.

| **Model** | **Dormancy induced by** | **Tested** | **Dormant** | **One AP per cycle** | **Memory** | **Network SR reset** | **Uptake inhibited** |
|---|---|---|---|---|---|---|---|
| Four-component | Reduced g<sub>CaL</sub> | 66 | 52 | 52 | 52 | 0 | 0 |
| Without three currents | Reduced g<sub>CaL</sub> | 2 | 2 | 2 | 2 | 0 | 0 |
| Full | Reduced g<sub>CaL</sub> | 61 | 51 | 47 | 38 | 14 | 6 |
| Full | 5 pA | 61 | 15 | 15 | 15 | 1 | 0 |
| Full | 10 pA | 61 | 31 | 31 | 18 | 0 | 0 |

Entries are numbers of parameter sets. Cells were selected for regular firing at the reference g<sub>CaL</sub> and memory at reduced g<sub>CaL</sub> in the original 4-Hz search. The full-model rows refer to the same 61 parameter sets. The one AP per cycle column counts dormant cells firing once in each of 30 cycles. The last two columns count cells exhibiting memory that still fired at least twice after restoration of Ca<sub>NSR</sub> or inhibition of SR uptake, respectively. The time step was 0.01 ms.

At the reference g_CaL_, 5 and 10 pA rendered 15 and 31 of the 61 full-model cells dormant, respectively. Each dormant cell fired once per cycle during 3-Hz stimulation. In the two examples shown in Figure 9B, C, Ca_NSR_ increased during stimulation and declined as the cells fired five and six additional APs, respectively. Thus, the full model reproduced post-stimulus firing when dormancy was induced as in our experiments.

At 5 pA, all 15 dormant cells exhibited memory. At 10 pA, 18 of the 31 dormant cells exhibited memory (Table 2). Comparing the same cells at both currents revealed two opposing effects of hyperpolarization. The additional 16 cells rendered dormant by 10 pA all exhibited memory. Of the 15 cells already dormant at 5 pA, however, only two exhibited memory at 10 pA. The other 13 cells generated 30 evoked APs at both currents but continued firing repeatedly only at 5 pA.

The 10-s criterion identified persistence of firing without specifying its duration. In the four-component cell in Figure 9A, the last AP occurred 16 s after stimulation. For the full-model parameter set illustrated in Figure 8C, simulated here at the reference g_CaL_ with a 5 or 10 pA holding current, firing persisted into the last 10 s of the 40-s post-stimulus observation following 3-Hz stimulation.

### Contribution of calcium accumulated in the SR during stimulation

Inhibiting SR uptake from the onset of stimulation preserved all 30 evoked APs but abolished memory in all 15 cells exhibiting memory at 5 pA and all 18 at 10 pA (Table 2). As with CPA in our experiments, this intervention interfered with SR calcium pumping both during and after stimulation. To isolate the contribution of the calcium accumulated during stimulation, we allowed SERCA to function throughout the simulation and changed SR calcium only at stimulus cessation.

We restored Ca_NSR_ to its value at the same time in the unstimulated cell, leaving V_m_, channel gating, cytosolic and subsarcolemmal calcium, and all other variables unchanged. Only one AP followed in each cell shown in Figure 9B, C. Restoring Ca_NSR_ abolished memory in 14 of 15 cells at 5 pA and all 18 at 10 pA. Thus, even with SERCA active, most cells no longer fired repeatedly.

To determine whether this effect required the full set of membrane currents, we returned to the four-component cell in Figure 8A. In the original 4-Hz simulation (Figure 10A, set 3355), g_CaL_ was reduced to 0.3712 nS/pF from the outset, with g_Kr_ of 0.06491 nS/pF, maximal NCX current of 225 pA/pF and P_up_ of 14.4 mM/s. During 20 evoked APs, Ca_NSR_ increased from 0.67 to 1.37 mM. Inhibiting SR uptake from stimulus onset or restoring calcium in both SR compartments at stimulus cessation abolished all 11 post-stimulus APs (Figure 10B, C).

**Figure 10.**
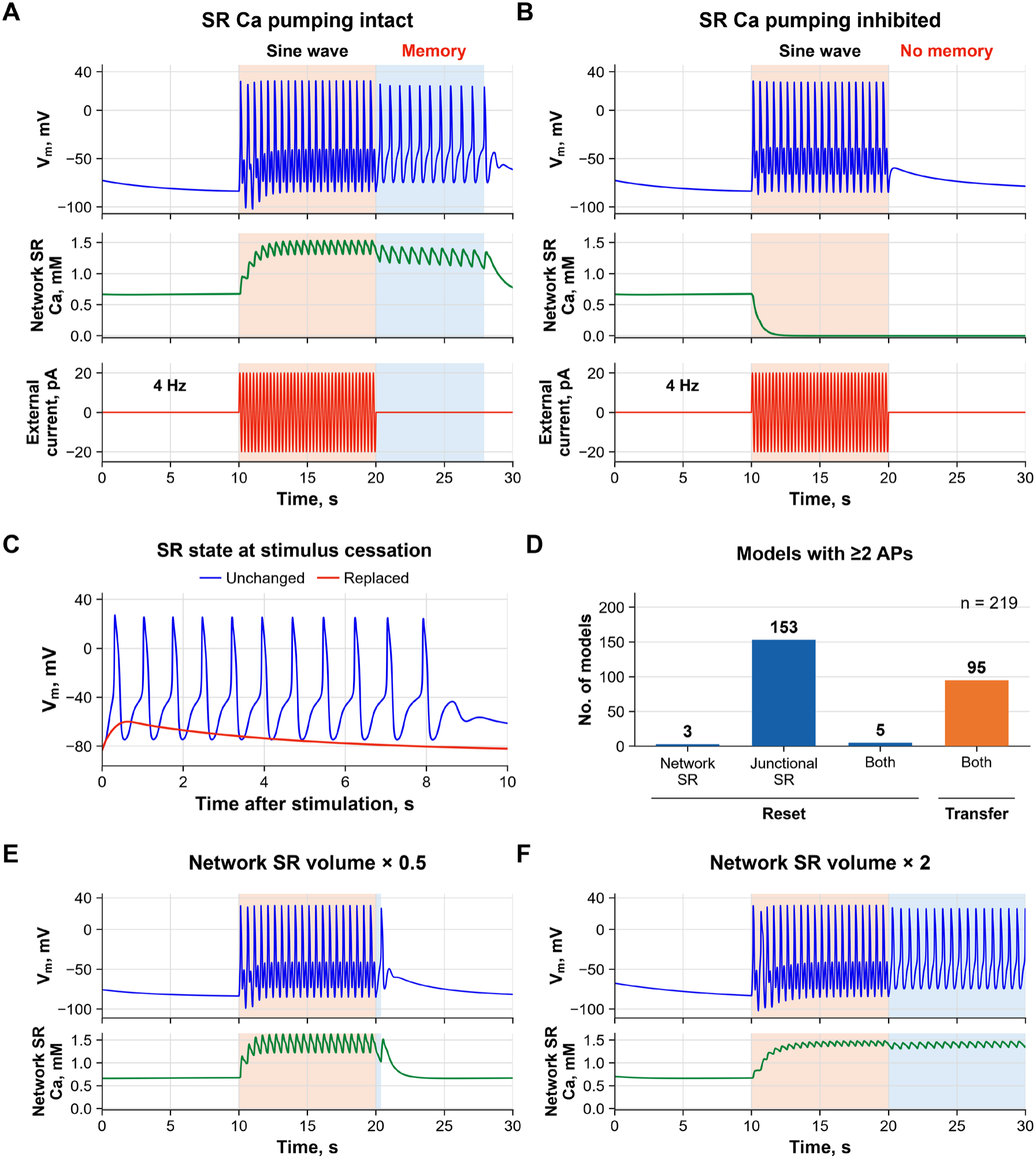
SR calcium loading and post-stimulus firing in the four-component model. Time courses of V_m_ (blue), Ca_NSR_ (green), and injected current (red, positive inward) with uptake intact (A) or inhibited from stimulus onset (B). Orange and blue shading indicate stimulation and post-stimulus firing. (C) V_m_ after stimulation in A with both SR compartments unchanged (blue) or reset to control values (red). (D) Of the 219 cells exhibiting memory, the number firing ≥2 APs after the indicated reset or transfer. (E, F) Same protocol as in A after halving (E) or doubling (F) network SR volume at fixed maximal total uptake capacity. See also Movie S1 that uses 3-Hz protocol.

Of the 219 four-component cells exhibiting memory, only three still fired repeatedly after restoration of network SR calcium alone, compared with 153 after restoration of junctional SR calcium alone (Figure 10D and Tables 1 and 3). In replacing junctional SR calcium we included free calcium and the fraction of calcium-bound calsequestrin. These interventions changed total cellular calcium.

**Table 3.** Firing after SR calcium replacement in three common-pool SAN cell models.

| **Model** | **Cells with memory** | **Network SR reset** | **Combined reset** | **Transfer** | **More APs after transfer** |
|---|---|---|---|---|---|
| Four-component | 219 | 3 | 5 | 95 | 1 |
| Without three currents | 399 | 0 | 0 | 323 | 5 |
| Full model | 69 | 16 | 16 | 53 | 50 |
| **Full, control below −20 mV** | **53** | **0** | **0** | **53** | **50** |

The reset and transfer columns give the number of cells firing ≥2 APs in 10 s after the indicated intervention. For combined reset, we restored calcium in both SR compartments to control values. For transfer, we assigned the stimulated values to the unstimulated cell. The last column gives the number of unstimulated cells that fired more APs after transfer than the corresponding stimulated cells fired without exchange. The last row includes 53 of the 69 cells exhibiting memory in the full model. The three omitted currents were I<sub>bNa</sub>, I<sub>bCa</sub>, and I<sub>st</sub>.

### Transfer of the SR calcium state to an unstimulated cell

If the calcium accumulated during stimulation supported subsequent AP firing, transferring it to a dormant cell might initiate firing. We therefore exchanged free calcium in both SR compartments and the fraction of calcium-bound calsequestrin between each stimulated cell and its unstimulated counterpart. In 95 of 219 pairs the unstimulated cell fired at least twice after transfer (Figure 10D and Table 3). With the same SR calcium load, the stimulated cell in Figure 10A fired 11 additional APs, whereas its unstimulated counterpart fired only once.

In the full model, the reverse could occur. The stimulated cell fired five additional APs (Figure 11A). Following the exchange, the stimulated cell remained silent and the unstimulated cell fired 30 APs (Figure 11B–D). Of the 69 cells exhibiting memory in the full model, 16 depolarized to within 2 mV of zero even without stimulation. All 16 retained memory when we restored Ca_NSR_ alone. In the remaining 53 cells, V_m_ stayed below −20 mV without stimulation and the same intervention abolished memory. In 50 of these 53 pairs, the unstimulated cell fired more APs after transfer than the stimulated cell fired without transfer. In the other three pairs, the AP counts were identical.

**Figure 11.**
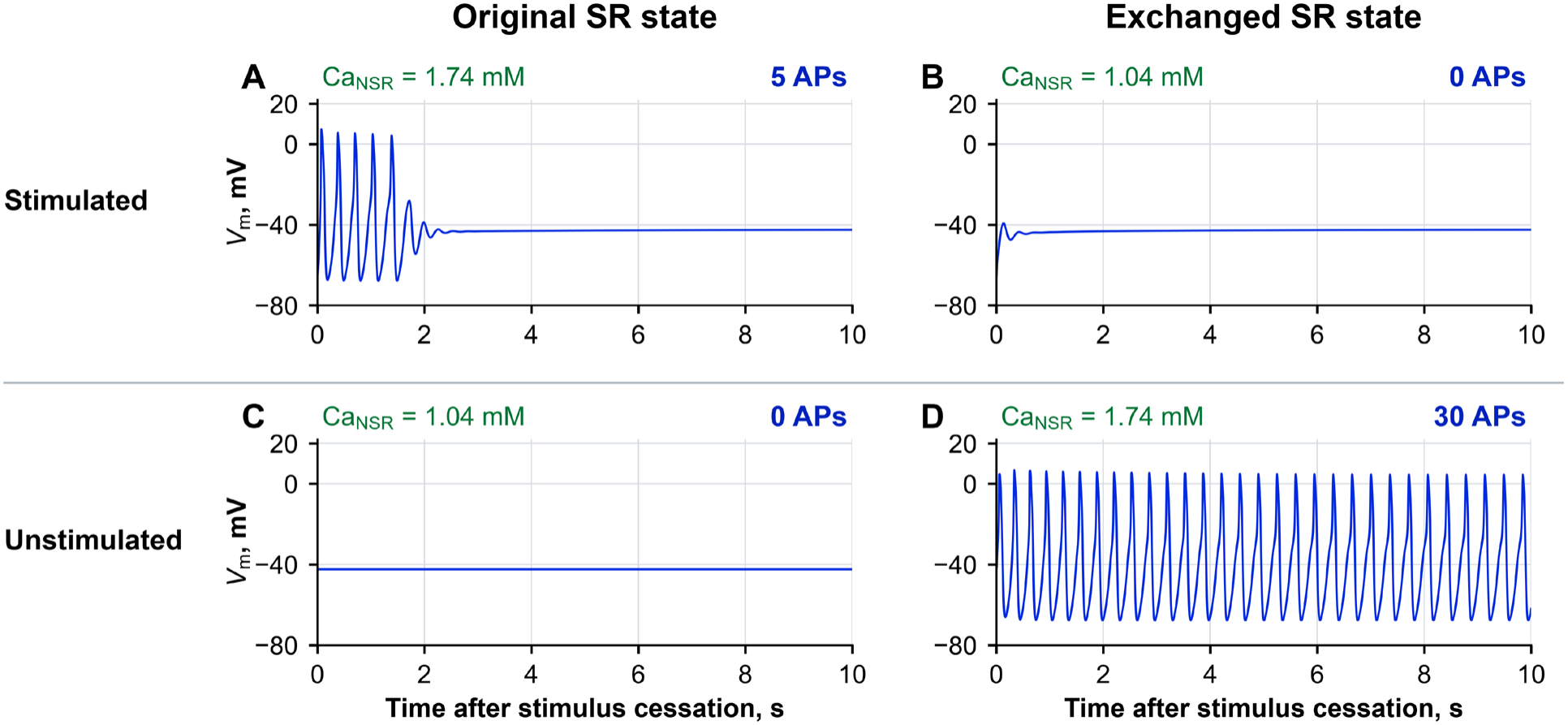
Reciprocal transfer of the SR calcium state in the full common-pool model. Time courses of V_m_ following 10 s with (A, B) or without (C, D) sine-wave stimulation (4 Hz, 20 pA). At time zero, we either left SR calcium unchanged (A, C) or exchanged free calcium concentrations in the network and junctional SR and the fraction of calcium-bound calsequestrin between the two cells (B, D). All other variables were left unchanged. Values of Ca_NSR_ at time zero are indicated in green. We used the parameters of Figure 8C (set 2667), with g_CaL_ reduced from the outset to 0.2784 nS/pF, P_up_ of 19.2 mM/s, and g_Kr_ and maximal NCX current at 140% of control.

### Effect of hyperpolarization after SR calcium loading

The transfer experiments indicated that the response to a given SR calcium load depended on the state of the recipient cell. In the 13 cells that exhibited memory at 5 pA but lost it at 10 pA, the larger outward current could have limited calcium accumulation during stimulation or prevented firing once the SR was loaded. We therefore repeated each simulation from the instant the sine wave ended, either maintaining or changing the holding current. Within each pair of simulations, all cellular variables were identical at stimulus cessation. Thus, this protocol tested whether electrical load could suppress the expression of an already acquired state.

In the cell shown in Figure 9B, increasing the holding current from 5 to 10 pA at stimulus cessation reduced the number of subsequent APs from five to one (Figure 9D). Thus, an increase in electrical load suppressed the expression of memory after stimulation had already established it. Conversely, after stimulation at 10 pA, the same cell fired only once if we maintained the current, but five times if we reduced it to 5 pA (Figure 9E). The absence of repeated firing at 10 pA therefore did not imply that the cell had failed to acquire a state capable of sustaining firing.

In all 13 cells, increasing the current from 5 to 10 pA at stimulus cessation prevented repeated firing, whereas decreasing it from 10 to 5 pA restored repeated firing. Neither change elicited APs in these 13 cells without prior stimulation. After excluding the first 250 ms, nine of the 13 cells still fired at least twice at 5 pA and none did so at 10 pA, irrespective of the current during stimulation. Of the two cells exhibiting memory at both holding currents, one fired even when we decreased the current without prior stimulation.

### Effects of network SR volume and L-type calcium current on memory

As SR calcium declined with each successive AP (Figure 6C), we reasoned that a cell storing more calcium during stimulation could fire longer afterward. We first varied stimulus duration in the four-component cell in Figure 10A, keeping the time of stimulus cessation and the phase of the last cycle constant. Following 1, 2, and 10 s of stimulation, the cell fired one, four, and 11 additional APs, respectively.

Longer stimulation also elicited more APs. To vary the amount of calcium stored at a given free calcium concentration without changing the number of evoked APs, we varied network SR volume (normally 1.16% of cell volume) and adjusted P_up_ inversely to maintain maximal total uptake capacity. At 50, 100, and 200% of the original volume, the same 20 APs evoked at 4 Hz were followed by 1, 11, and 17 APs, respectively, in 10 s (Figure 10A, E, F). At 3 Hz, each of the 30 stimulus cycles elicited one AP at all three volumes. In the next 10 s, the cell fired 2, 17, and 19 APs, respectively (Movie S1). In separate 4-Hz simulations at 75, 100, and 125% of the original network SR volume, the cell fired 1, 11, and 62 APs, respectively, in 40 s after the 20 evoked APs. Each unstimulated control remained dormant.

In other cells, increasing network SR volume initiated firing even without stimulation. We therefore repeated the simulations for all 10,000 parameter combinations in the four-component model at 50, 100, and 200% of the original volume (time step, 0.005 ms). Of the 5,882 cells that remained dormant and fired during stimulation at all three volumes, 11, 119, and 483 exhibited memory, respectively (Figure 12A).

**Figure 12.**
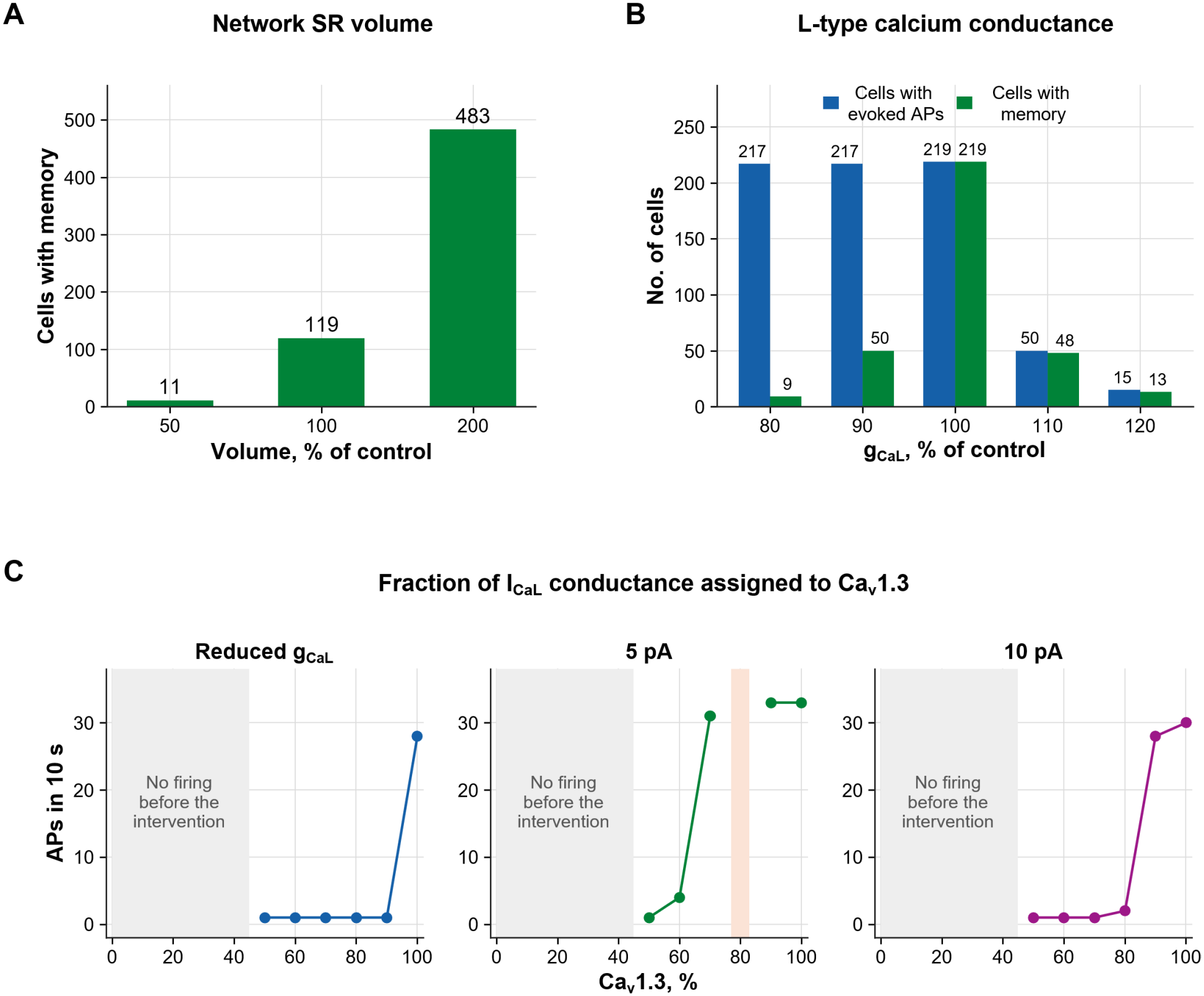
Effects of SR volume, g_CaL_, and voltage dependence of I_CaL_ activation on post-stimulus firing. (A) Number of four-component cells exhibiting memory among 5,882 cells dormant and responsive to stimulation at all three network SR volumes. (B) Of the 219 four-component cells exhibiting memory at their original g_CaL_, the number remaining dormant and firing during stimulation (blue) and the number exhibiting memory (green) after varying g_CaL_. A and B used 4-Hz stimulation. (C) At fixed maximal conductance within each protocol, APs during the 10 s following 3-Hz stimulation in the full model (set 2667). We reduced g_CaL_ to 0.2784 nS/pF or maintained g_CaL_ at 0.464 nS/pF and applied 5 or 10 pA. Gray indicates absence of spontaneous firing before the intervention. In the orange band, spontaneous firing persisted at 5 pA. These cases were excluded from the test of memory.

Increasing calcium entry through I_CaL_ could also increase SR loading. However, I_CaL_ itself contributes to diastolic depolarization. In the 219 four-component cells exhibiting memory at their original g_CaL_, reducing g_CaL_ by 20% left 217 dormant cells that fired during stimulation, but only nine exhibited memory. Increasing g_CaL_ by 20% initiated firing without stimulation in 204 cells. Of the 15 cells that remained dormant, 13 exhibited memory (Figure 12B). Thus, the number of cells exhibiting memory decreased at both extremes of g_CaL_ for different reasons.

To determine whether the increase in g_CaL_ could sustain spontaneous firing without SR calcium cycling, we set both SR calcium uptake and release to zero before equilibration. At the higher conductance, none of the 219 cells reached 0 mV during the 30-s recording following 5 s of equilibration. At the original conductance, one cell generated 51 APs during the same interval. Thus, the spontaneous firing elicited by increasing g_CaL_ in the 204 cells still depended on SR calcium cycling under these conditions (SANC-Memory Repository).

To determine whether the voltage dependence of I_CaL_ activation influenced post-stimulus firing, we varied the relative contributions of Ca_v_1.2 and Ca_v_1.3 while keeping total maximal g_CaL_ constant within each protocol. We used the steady-state activation curves of the CRU model (Maltsev et al., 2022b), with half-activation voltages of −6.6 mV for Ca_v_1.2 and −13.5 mV for Ca_v_1.3 and a slope factor of 6 mV for both. We assigned 0 to 100% of g_CaL_ to Ca_v_1.3 in increments of 10% and the remainder to Ca_v_1.2. We used the conductance-weighted average of these curves as the steady-state value of the activation gate. This is equivalent to summing the two currents because they share the same activation time constant, inactivation gates and reversal potential. Calcium-dependent inactivation was determined by the common subsarcolemmal calcium concentration. At 100% Ca_v_1.3, the activation curve coincided with that of the original common-pool model.

In the cell in Figure 8C, the reference g_CaL_ supported spontaneous firing only when at least 50% of the conductance was assigned to Ca_v_1.3 (Figure 12C). At 60%, 30 evoked APs were followed by four APs at 5 pA and one at 10 pA. At 90%, the same stimulus was followed by 33 and 28 APs, respectively. With reduced g_CaL_ and no holding current, the cell exhibited memory only at 100% Ca_v_1.3. These fractions apply to this parameter set and do not establish the contribution of either isoform in rabbit SAN cells.

### SR-based memory helps sustain firing during local cholinergic inhibition in SAN tissue

We further reasoned that, similar to isolated cells, the SR of an intrinsically dormant cell within the SAN network can also accumulate calcium when rhythmically excited by neighboring pacemaker cells. We then asked whether such a “primed” cell retaining this calcium-dependent memory could, in turn, sustain firing in the driving pacemaker cells when their intrinsic automaticity is temporarily suppressed. To test this reciprocal mechanism, we constructed a 5 × 5 model network in which nine spontaneously firing cell models were placed at the center, surrounded by 16 intrinsically dormant cell models at the periphery (Figure 13A).

**Figure 13.**
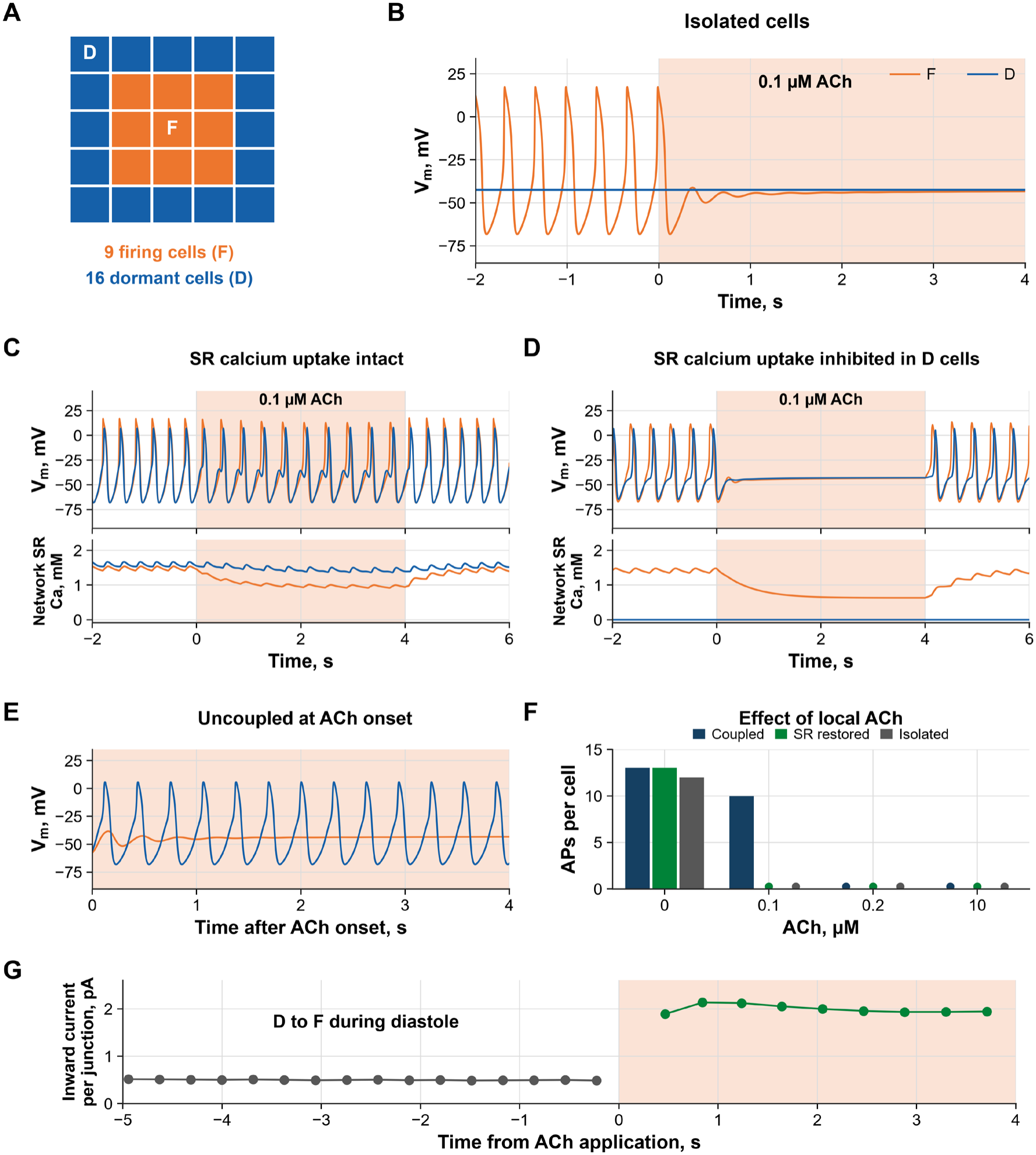
Effect of calcium accumulated in previously dormant cells on firing during local ACh application. (A) Firing (F, orange) and dormant (D, blue) cells before coupling. Letters mark the cells shown in the recordings. Shading indicates ACh exposure of F cells only. (B) V_m_ in isolated cells. (C, D) V_m_ and free network SR calcium with coupling maintained and SR uptake intact (C) or inhibited throughout in D cells (D). (E) Same preparation as in C, uncoupled at ACh onset. (F) APs per central cell in 4 s at the indicated ACh concentrations with coupling intact, after restoration of both SR calcium compartments in D cells at ACh onset, or in isolation. Dots indicate zero APs. (G) Each point represents the mean current entering the central group from its peripheral neighbors during diastolic depolarization, averaged over the 12 connecting junctions and the interval 150–50 ms before the center cell crossed 0 mV. Positive values indicate inward current. Points are plotted at the time of the corresponding AP. We included 16 APs before ACh and nine during exposure. The first AP during exposure was omitted because the averaging interval began before ACh application.

We used the full model with g_Kr_ and maximal NCX current at 140% of control. Central and peripheral cells had g_CaL_ of 0.5568 and 0.2784 nS/pF and P_up_ of 12 and 21.6 mM/s, respectively. After 15 s in isolation, we coupled nearest neighbors for 10 s and then applied acetylcholine (ACh) to the central cells alone for 4 s. In the model, ACh activated I_KACh_, shifted the voltage dependence of I_f_ activation and reduced I_CaL_ and SR calcium uptake. We selected this example after testing several array sizes, junctional conductances and ACh concentrations (SANC-Memory Repository).

In isolation, 0.1 µM ACh stopped firing in the central cells. The peripheral cells were dormant (Figure 13B). Upon coupling, the central cells excited their dormant neighbors. Each cell fired 16 APs during the last 5 s before ACh application and continued firing throughout the 4 s of ACh exposure, generating 10 APs (Figure 13C and Movie S2). When we set P_up_ to zero in the peripheral cells from the outset, each cell still fired 13 APs during the 5 s before ACh application. Firing ceased throughout the array during ACh exposure and resumed after ACh removal (Figure 13D).

Inhibiting SR uptake from the outset also slowed firing before ACh application. We therefore allowed all cells to fire as in Figure 13C and intervened only at ACh onset. Upon uncoupling, each previously dormant peripheral cell fired 13 APs, whereas the central cells fired at most once (Figure 13E). With coupling maintained, restoring Ca_NSR_ only in peripheral cells to its value in time-matched isolated controls abolished firing throughout the array. Restoring calcium in both SR compartments had the same effect (Figure 13F). Inhibiting peripheral SR uptake from ACh onset allowed each cell to fire once. Thus, firing during local inhibition depended on both the calcium accumulated before ACh application and continued peripheral SR uptake.

For all 10 APs during ACh exposure, V_m_ crossed 0 mV in the central cell 31–62 ms before it did in the corner cell (Figure 13C). To determine how the peripheral cells influenced their neighbors before the AP upstroke, we calculated the current flowing across the 12 junctions between the two populations during diastolic depolarization. For each pair we multiplied the junctional conductance by the peripheral cell’s V_m_ minus that of its central neighbor. The mean inward current increased from 0.50 pA per junction before ACh application to 1.99 pA during exposure (Figure 13G). Thus, a cell could contribute to diastolic depolarization of its neighbors without being the first cell to generate an AP.

The extent of this support depended on the degree of cholinergic inhibition. At 0.2 and 10 µM ACh, firing ceased even with peripheral SR uptake intact. We also tested a 7 × 7 array with 25 spontaneously firing cells at the original parameter values surrounded by 24 dormant cells with the same parameters as in Figure 13. Each cell fired nine APs during exposure to 0.1 µM ACh. None fired when we inhibited peripheral SR uptake or restored peripheral SR calcium at ACh onset (SANC-Memory Repository).

### Selection of model cells and numerical controls

For the transition from spontaneous firing to dormancy (Figures 8 and 9), we required ≥15 spontaneous APs at 1.5–4.5 Hz, a cycle length coefficient of variation <0.10, minimum V_m_ below −40 mV and peak V_m_ above 0 mV in the last 10 s of a 35-s simulation at the reference g_CaL_. We required V_m_ to remain below 0 mV during the 10-s baseline and the subsequent 20-s unstimulated recording. Because these cells were selected for memory at reduced g_CaL_, the fraction exhibiting memory during hyperpolarization does not estimate its incidence in isolated SAN cells.

Because some unstimulated cells depolarized nearly to 0 mV, we repeated the 4-Hz analysis with a more stringent definition of dormancy. When we required V_m_ to remain below −20 mV without stimulation and retained 0 mV as the AP threshold, 53 of 2,622 cells that fired during stimulation in the full model and 217 of 4,929 in the four-component model exhibited memory. Restoring Ca_NSR_ abolished memory in all 53 and in 216 of 217, respectively. Excluding APs during the first 250 ms or the first second after stimulation reduced the number of cells meeting the criterion for memory in all three models (Table 1).

We integrated the common-pool equations by the forward Euler method in double precision. The conductance-switch simulations in Figure 8 used LSODA with relative and absolute tolerances of 1e-9 and 1e-12, respectively, and output sampled every 0.5 ms. For individual cells we generally used a time step of 0.01 ms and recorded V_m_ every 1 ms. In the four-component model, we excluded 539 simulations with nonpositive subsarcolemmal calcium and 50 with V_m_ below −160 mV. Halving the integration step and the recording interval reduced the exclusions to 135. Of the 7,324 dormant four-component cells, 7,189 yielded valid stimulated simulations at the smaller time step, and 6,213 fired during stimulation. The same 219 cells exhibited memory, and 212 generated the same number of post-stimulus APs.

All 687 cells exhibiting memory in the original three-model screen retained memory at the smaller Euler time step. Independent LSODA integration of this selected cohort confirmed memory in 685 cells. Restoring Ca_NSR_ abolished memory in 215 of the 218 four-component cells in which LSODA confirmed memory. In both tests, 50 of 53 unstimulated cells in the full model generated more APs after transfer than their stimulated counterparts.

In a separate test of the full model with all four parameters at their reference values, 5 pA failed to induce dormancy. At 10 pA the cell became dormant and generated only one AP after 30 evoked APs. Halving the integration step to 0.005 ms reproduced the effects of changing the holding current at stimulus cessation in all 15 pairs (Figure 9D, E). At 10 pA one additional cell became dormant and exhibited memory at both 0.005 and 0.0025 ms. At 0.01 ms this cell fired without stimulation. Halving the integration step did not change the AP counts in the comparison of Ca_v_1.2 and Ca_v_1.3 (Figure 12C).

Tonic hyperpolarization often drove V_m_ below −160 mV or yielded nonpositive calcium concentrations in the reduced models. Only two of the 66 four-component simulations at 5 pA and none at 10 pA met the numerical criteria. Neither of the two cells became dormant. Of the two cells lacking three currents, one yielded valid recordings at both currents. It fired one AP after stimulation at 5 pA and two at 10 pA (SANC-Memory Repository).

In the local ACh simulations (Figure 13), we coupled nearest neighbors with a junctional conductance of 0.6 nS per pair and used a cell capacitance of 32 pF. We recorded V_m_ every 1 ms. Halving the integration step from 0.005 to 0.0025 ms preserved all 10 APs per cell at 0.1 µM ACh. Delaying ACh application by 75, 150, or 225 ms also preserved all 10 APs, whereas the cells fired at most once with peripheral SR uptake inhibited.

## DISCUSSION

### Major findings

This study demonstrates short-term, history-dependent automaticity in individual rabbit SAN cells. Brief electrical stimulation enabled previously dormant cells to continue firing and accelerated slow-firing cells after stimulus cessation. SERCA inhibition with CPA abolished post-stimulus memory despite preserved stimulus-driven AP firing in the analyzed cells. Together with numerical simulations, these findings identify SERCA-dependent SR calcium loading as a biophysical mechanism linking recent excitation to subsequent pacemaker activity.

### SR calcium loading as the primary stored state

In our experiments with SERCA inhibition by CPA, post-stimulus memory was lost in all eight analyzed cells despite preserved 1:1 stimulus capture. Together with the numerical simulations, these observations support SERCA-dependent SR calcium loading as a mechanism linking recent excitation to subsequent pacemaker activity.

Within the coupled-clock framework, AP firing during stimulation promotes calcium entry through I_CaL_, and SERCA-dependent uptake refills the SR with calcium. A sufficiently loaded SR can generate LCRs after the stimulus ends. These releases activate inward I_NCX_, accelerate diastolic depolarization, and increase the probability of subsequent APs. As SR calcium content declines, LCR signals wane, diastolic NCX support decreases, and the cell returns to a slow-firing or dormant state. SR calcium load thus acts as a short-term memory variable that stores information about recent activity and influences future AP generation. This interpretation is consistent with previous work showing that the LCR period in rabbit SAN cells depends on SR calcium replenishment kinetics and that CPA dose-dependently suppresses spontaneous AP firing (Vinogradova et al., 2010). Our results extend this framework by showing how recent excitation can establish a transient firing-permissive state in otherwise dormant or slow-firing cells.

The CPA experiments did not distinguish between the contributions of SR calcium uptake during and after stimulation. In the simulations we could remove the calcium accumulated during stimulation without inhibiting the pump. Restoring network SR calcium to its unstimulated value usually abolished memory. Conversely, an unstimulated cell could fire repeatedly when given the SR calcium state of the stimulated cell. In some instances, it generated more APs than the cell that had accumulated the calcium. Thus, the SR retains information about previous excitation, whereas the state of the recipient cell determines how effectively this information is expressed.

This distinction was particularly evident when we changed the holding current at stimulus cessation (Figure 9D, E). The two simulations of the same cell started the post-stimulus period with identical SR calcium loads and identical values of all other cellular variables. The cell continued firing with the smaller outward current and returned to dormancy with the larger current. Thus, the absence of repeated post-stimulus APs does not necessarily indicate insufficient SR calcium loading. A stronger outward current can suppress firing even after stimulation has established a state capable of supporting repeated APs.

The voltage dependence of I_CaL_ activation also influenced post-stimulus firing (Figure 12C). Because Ca_v_1.3 activates at more negative potentials than Ca_v_1.2, increasing the fraction of conductance assigned to Ca_v_1.3 allows more inward current to flow during diastolic depolarization. In the selected full-model cell, this generally favored continued firing (i.e. memory), but the effect depended on how we induced dormancy. With the original g_CaL_, a Ca_v_1.3 fraction of 60% supported repeated firing at 5 pA but only one AP at 10 pA. At 90% the cell fired repeatedly at both holding currents. When we induced dormancy by reducing g_CaL_ itself, repeated firing occurred only when we assigned the entire conductance to Ca_v_1.3. Thus, the effect of shifting activation to more negative potentials depended on both the available conductance and the opposing electrical load.

### A general rate-dependent mechanism of memory linked to SR function in cardiac cells

Rate-history dependence is well established in working myocardium, particularly in AP duration (APD) accommodation, alternans, and ventricular cardiac memory (Rosen and Bergfeldt, 2015). In paced ventricular myocytes, APD cannot always be predicted from the immediately preceding diastolic interval because ionic concentrations, recovery processes, and calcium cycling accumulate the effects of pacing over multiple beats. Models that include intracellular calcium state variables are therefore needed to account for calcium-transient alternans and APD dynamics when calcium cycling exhibits its own nonlinear behavior (Shiferaw et al., 2006).

The mechanistic parallel with our SAN results is SR calcium load. In ventricular myocytes, beat-to-beat maps can include myoplasmic and SR calcium as state variables, and SR release depends steeply on load under conditions that produce calcium-transient alternans. In working myocardium, this memory regulates electromechanical output, including calcium-transient amplitude, APD dynamics, contraction, and arrhythmia susceptibility.

In SAN cells, its output is chronotropic: support for diastolic depolarization, impulse timing, and recruitment from dormancy or slow firing. This comparison suggests a general cardiac memory substrate whose physiological output depends on cell type. The memory phenomenon described here is a form of cellular hysteresis: the post-stimulus functional state differs from the pre-stimulus state despite restoration of the same external current condition. This history dependence is consistent with theoretical work predicting hysteresis and bistability in models that couple membrane excitability to intracellular calcium oscillations (Kusters et al., 2007). Near the boundary between dormancy and automaticity, small changes in SR calcium load may determine whether the next AP occurs.

### Memory in a brain-like pacemaker network

Recent tissue studies place single-cell memory within a distributed signaling network. SAN impulses emerge from heterogeneous local calcium signals within and among cells of the HCN4-positive meshwork (Bychkov et al., 2020). Some cells generate AP-induced calcium transients, whereas others generate LCRs without AP-induced transients; in some regions, LCRs in one cell precede AP-induced transients in adjacent cells. Synchronized macroscopic output thus emerges from microscopic signaling complexity, resembling multiscale signal emergence in neuronal networks.

Further studies revealed a brain-like SAN cytoarchitecture in which the pacemaker-cell meshwork is intertwined with an autonomic plexus, peripheral glial cells, and interstitial cells or telocytes (Bychkov et al., 2022). Application of S100B altered the spatiotemporal distribution of calcium signals and increased variability in SAN impulse rate and rhythm.

Within this framework, cellular memory provides a means of integrating recent activity with autonomic, humoral, metabolic, mechanical, and electrotonic inputs. Such history dependence could help determine which cells or clusters lead, follow, remain dormant, or are recruited after perturbation, allowing prior network activity to influence subsequent impulse timing.

Our model simulations demonstrated that short-term memory in intrinsically dormant cells within a sinoatrial node (SAN) cellular network can sustain rapid firing and maintain synchronous output despite waning drive from faster pacemaker cells, specifically under strong local perturbation with ACh (Figure 13 and Movie S2). Interestingly, although continued firing under ACh depended on the peripheral cells, the central cells still fired first. Close inspection of the V_m_ time courses in both cell types prior to each action potential (Figure 13C, orange shading) revealed a bidirectional interaction: membrane potential rises more rapidly during diastolic depolarization in the peripheral cell, electrotonically priming and stimulating the central cells to fire first, which in turn trigger an AP in the peripheral cell. This process represents a novel local network pacemaker mechanism, namely subthreshold phase priming without a full pacemaker shift. Notably, this donor-assisted initiation contrasts with the previously proposed inhibitory electrotonic sink mechanism (Fenske et al., 2020), in which non-firing dormant cells exert a tonic hyperpolarizing load that slows the network. Future studies will further clarify how these distinct modes of intercellular interaction, including those mediated by dormant cells, govern SAN function.

### Implications for SAN reserve, dysfunction, and aging

Our findings indicate that dormant and slow-firing SAN cells constitute a dynamically recruitable functional reserve. Persistence of a firing-permissive state allows cells near the threshold of automaticity to remain active after a transient stimulus has ended. At the tissue level, we propose that this memory provides a local buffering capacity against an immediate return to quiescence as the SAN approaches sinus arrest.

Computational studies support this link between calcium cycling and pacemaker robustness. Intracellular calcium cycling destabilizes the quiescent equilibrium and strengthens resistance to hyperpolarizing loads (Kurata et al., 2012), while expanding the parametric regime for flexible spontaneous firing (Maltsev and Lakatta, 2013). At the tissue scale, combining the calcium clock with intercellular coupling and cellular heterogeneity increases resistance to stimulus-induced annihilation (Li et al., 2018). The persistence observed in our experiments provides a cellular mechanism through which recent activity could contribute to this robustness. This framework also offers insight into SAN dysfunction and aging. Reduced SERCA activity (Liu et al., 2014), lower expression of L-type calcium channels (Jones et al., 2007) and HCN channels (Huang et al., 2007), and deficient cAMP-dependent signaling (Liu et al., 2014) accompany aging and can shift cells toward slow firing or dormancy. Fibrosis in aged SAN tissue (Moghtadaei et al., 2016) further disrupts communication. These changes, together with reduced SR calcium capacity, are expected to impair recruitment and persistence of automaticity, depleting functional reserve and predisposing the SAN to dysfunction. The resulting erosion of history-dependent coordination offers a mechanistic parallel with memory dysfunction in aging neural circuits (Wilson et al., 2006) and a framework for rhythm fragmentation, sinus node dysfunction, and arrhythmic vulnerability in the aging heart. The net effect of cellular memory on tissue behavior will nevertheless depend on electrotonic source-sink balance, gap junctional coupling, autonomic input, and the spatial distribution of dormant and active clusters, which may favor either stabilization or destabilization.

### Limitations and future directions

Our experimental study was performed at the single-cell level. Tissue studies will determine whether cellular memory contributes to SAN reserve, leading-pacemaker shifts, recovery from pauses, arrhythmia susceptibility, or resistance to annihilation-like loss of pacemaking (Li et al., 2018). They should also test how autonomic stimulation, blood-borne factors, metabolic state, and stretch modify these effects. A useful modeling bridge would examine whether SR-based memory contributes to RR interval memory signatures (Moen et al., 2022) and complex local signal processing within SAN tissue (Bychkov et al., 2020; Bychkov et al., 2022; Norris and Maltsev, 2023; Okamura et al., 2026; Tagirova et al., 2026).

Additional cellular processes may contribute to memory over different timescales. For instance, voltage and history-dependent gating of HCN (Mannikko et al., 2005), as well as ultra-slow inactivation of I_CaL_ (Boyett et al., 1994) and I_Na_ (Maltsev et al., 1998) observed in ventricular myocytes, merit investigation in SAN cells. Longer or repeated stimulation could also engage phosphorylation of coupled-clock proteins, including phospholamban, calcium release channels, and L-type calcium channels. CaMKII functions as a biochemical integrator of calcium signals, whereas PKA is activated by cAMP, whose production is regulated by calcium-activated AC1 and AC8 in SAN cells (Mattick et al., 2007; Younes et al., 2008). Their interaction with SR loading could connect short-term changes in store readiness to longer-lasting adjustments of pacemaker function.

### Summary and conclusions

Brief electrical stimulation leaves individual SAN cells in a transient firing-permissive state, linking past excitation to future pacemaker activity. Our experiments and simulations identify SERCA-dependent SR calcium loading as a biophysical substrate for this short-term memory. Together with prior observations of calcium-clock persistence under voltage clamp and SR-linked memory in working myocardium, these findings support a general principle: SR calcium load is a cardiac memory variable with cell-type-specific outputs. In the SAN network, this principle provides a mechanistic basis for history-dependent impulse timing and reserve recruitment, with potential consequences for adaptive network behavior.

## DATA AND CODE AVAILABILITY

Experimental data are available in Harvard Dataverse: https://doi.org/10.7910/DVN/P9EFVK.

The code and data for the common-pool and network simulations are available in the SANC-Memory repository, referred to in the text as the SANC-Memory Repository: https://github.com/alexmaltsev/SANC-Memory

The CRU-based model (JGP_202113061_stable.dpr) is available in the CRU-based-SANC-model repository, referred to in the text as the CRU-based-SANC-model Repository: https://github.com/victoramaltsev/CRU-based-SANC-model-JGP2022

Experimental AP data were analyzed using our custom SANC-AP-analysis program, available in the repository referred to in the text as the SANC-AP-analysis Repository: https://github.com/victoramaltsev/SANC-AP-analysis

## ACKNOWLEDGMENTS

This research was supported by the Intramural Research Program of the National Institutes of Health. The contributions of NIH authors are considered works of the United States Government. The findings and conclusions presented in this paper are those of the authors and do not necessarily reflect the views of the NIH or the U.S. Department of Health and Human Services. The authors acknowledge Bruce D. Ziman for skillful isolation of sinoatrial node cells.

## SUPPLEMENTAL MOVIES

**Movie S1. Effect of network SR volume on post-stimulus firing.** We stimulated the four-component cell of Figure 10A at 3 Hz for 10 s (20 pA peak). At 50, 100, and 200% of the original network SR volume, the cell fired once per cycle and generated 2, 17, and 19 additional APs, respectively, in the next 10 s. Time zero denotes stimulus cessation. The blue and green traces show membrane potential and free network SR calcium. The red trace shows the preceding second of current. In the schematic, rectangle area represents network SR volume and the fraction filled in green represents free calcium concentration. The simulation is displayed at 30 frames/s.

**Movie S2. Previously dormant cells sustain firing during local cholinergic inhibition.** We applied 0.1 µM ACh for 4 s to the nine central cells of the 5 × 5 cell network in Figure 13. The outline identifies the exposed cells. The maps show membrane potential. Orange and blue traces show the center (C) and a peripheral corner cell (P), respectively. Green indicates free network SR calcium in the corner cell. With peripheral SR uptake intact, each cell fired 10 APs during ACh exposure. With peripheral uptake inhibited from the outset, firing ceased during exposure and resumed after ACh removal. The simulation is displayed at 30 frames/s.

## NONSTANDARD ABBREVIATIONS

Ach: acetylcholine;
AP: action potential;
CPA: cyclopiazonic acid;
LCR: local calcium release;
NCX: Na/Ca exchanger;
LSODA: Livermore Solver for Ordinary Differential Equations with Automatic method switching
SAN: sinoatrial node;
SERCA: sarco/endoplasmic reticulum calcium ATPase;
SR: sarcoplasmic reticulum;
V_m_: membrane potential.

## REFERENCES

Boyett, M.R., H. Honjo, S.M. Harrison, W.J. Zang, and M.S. Kirby. 1994. Ultra-slow voltage-dependent inactivation of the calcium current in guinea-pig and ferret ventricular myocytes. Pflugers Arch. 428:39–50.

Boyett, M.R., H. Honjo, and I. Kodama. 2000. The sinoatrial node, a heterogeneous pacemaker structure. Cardiovasc Res. 47:658–687.

Bychkov, R., M. Juhaszova, M. Calvo-Rubio Barrera, L.A.H. Donald, C. Coletta, C. Shumaker, K. Moorman, S.T. Sirenko, A.V. Maltsev, S.J. Sollott, and E.G. Lakatta. 2022. The Heart’s Pacemaker Mimics Brain Cytoarchitecture and Function: Novel Interstitial Cells Expose Complexity of the SAN. JACC Clin Electrophysiol. 8:1191–1215.

Bychkov, R., M. Juhaszova, K. Tsutsui, C. Coletta, M.D. Stern, V.A. Maltsev, and E.G. Lakatta. 2020. Synchronized cardiac impulses emerge from multi-scale, heterogeneous local calcium signals within and among cells of heart pacemaker tissue. JACC Clin Electrophysiol. 6:907–931.

Fenske, S., K. Hennis, R.D. Rotzer, V.F. Brox, E. Becirovic, A. Scharr, C. Gruner, T. Ziegler, V. Mehlfeld, J. Brennan, I.R. Efimov, A.G. Pauza, M. Moser, C.T. Wotjak, C. Kupatt, R. Gonner, R. Zhang, H. Zhang, X. Zong, M. Biel, and C. Wahl-Schott. 2020. cAMP-dependent regulation of HCN4 controls the tonic entrainment process in sinoatrial node pacemaker cells. Nat Commun. 11:5555.

Huang, X., P. Yang, Y. Du, J. Zhang, and A. Ma. 2007. Age-related down-regulation of HCN channels in rat sinoatrial node. Basic Res Cardiol. 102:429–435.

Jones, S.A., M.R. Boyett, and M.K. Lancaster. 2007. Declining into failure: the age-dependent loss of the L-type calcium channel within the sinoatrial node. Circulation. 115:1183–1190.

Joyner, R.W., and F.J. van Capelle. 1986. Propagation through electrically coupled cells. How a small SA node drives a large atrium. Biophys J. 50:1157–1164.

Kim, M.S., A.V. Maltsev, O. Monfredi, L.A. Maltseva, A. Wirth, M.C. Florio, K. Tsutsui, D.R. Riordon, S.P. Parsons, S. Tagirova, B.D. Ziman, M.D. Stern, E.G. Lakatta, and V.A. Maltsev. 2018. Heterogeneity of calcium clock functions in dormant, dysrhythmically and rhythmically firing single pacemaker cells isolated from SA node. Cell Calcium. 74:168–179.

Kurata, Y., I. Hisatome, and T. Shibamoto. 2012. Roles of Sarcoplasmic Reticulum Ca^2+^ Cycling and Na^+^/Ca^2+^ Exchanger in Sinoatrial Node Pacemaking: insights from bifurcation analysis of mathematical models. Am J Physiol Heart Circ Physiol. 302:H2285–H2300.

Kusters, J.M., J.M. Cortes, W.P. van Meerwijk, D.L. Ypey, A.P. Theuvenet, and C.C. Gielen. 2007. Hysteresis and bistability in a realistic cell model for calcium oscillations and action potential firing. Phys Rev Lett. 98:098107.

Lakatta, E.G., V.A. Maltsev, and T.M. Vinogradova. 2010. A coupled SYSTEM of intracellular Ca^2+^ clocks and surface membrane voltage clocks controls the timekeeping mechanism of the heart’s pacemaker. Circ Res. 106:659–673.

Li, K., Z. Chu, and X. Huang. 2018. Annihilation of the pacemaking activity in the sinoatrial node cell and tissue. AIP Advances. 8:125319.

Liu, J., S. Sirenko, M. Juhaszova, S.J. Sollott, S. Shukla, Y. Yaniv, and E.G. Lakatta. 2014. Age-associated abnormalities of intrinsic automaticity of sinoatrial nodal cells are linked to deficient cAMP-PKA-Ca^2+^ signaling. Am J Physiol Heart Circ Physiol. 306:H1385–1397.

Louradour, J., O. Bortolotti, E. Torre, I. Bidaud, N. Lamb, A. Fernandez, J.Y. Le Guennec, M.E. Mangoni, and P. Mesirca. 2022. L-Type Cav1.3 Calcium Channels Are Required for Beta-Adrenergic Triggered Automaticity in Dormant Mouse Sinoatrial Pacemaker Cells. Cells. 11:1114.

Maltsev, A.V., M.D. Stern, E.G. Lakatta, and V.A. Maltsev. 2022a. Functional heterogeneity of cell populations increases robustness of pacemaker function in a numerical model of the sinoatrial node tissue. Front Physiol. 13:845634.

Maltsev, A.V., M.D. Stern, and V.A. Maltsev. 2022b. Disorder in Ca^2+^ release unit locations confers robustness but cuts flexibility of heart pacemaking. J Gen Physiol. 154:e202113061.

Maltsev, V.A., and E.G. Lakatta. 2009. Synergism of coupled subsarcolemmal Ca^2+^ clocks and sarcolemmal voltage clocks confers robust and flexible pacemaker function in a novel pacemaker cell model. Am J Physiol Heart Circ Physiol. 296:H594–H615.

Maltsev, V.A., and E.G. Lakatta. 2013. Numerical models based on a minimal set of sarcolemmal electrogenic proteins and an intracellular Ca clock generate robust, flexible, and energy-efficient cardiac pacemaking. J Mol Cell Cardiol. 59:181–195.

Maltsev, V.A., H.N. Sabbah, R.S. Higgins, N. Silverman, M. Lesch, and A.I. Undrovinas. 1998. Novel, ultraslow inactivating sodium current in human ventricular cardiomyocytes. Circulation. 98:2545–2552.

Mannikko, R., S. Pandey, H.P. Larsson, and F. Elinder. 2005. Hysteresis in the voltage dependence of HCN channels: conversion between two modes affects pacemaker properties. J Gen Physiol. 125:305–326.

Mattick, P., J. Parrington, E. Odia, A. Simpson, T. Collins, and D. Terrar. 2007. Ca^2+^-stimulated adenylyl cyclase isoform AC1 is preferentially expressed in guinea-pig sino-atrial node cells and modulates the I_f_ pacemaker current. J Physiol. 582:1195–1203.

Moen, J.M., C.H. Morrell, M.G. Matt, I. Ahmet, S. Tagirova, M. Davoodi, M. Petr, S. Charles, R. de Cabo, Y. Yaniv, and E.G. Lakatta. 2022. Emergence of heartbeat frailty in advanced age I: perspectives from life-long EKG recordings in adult mice. Geroscience. 44:2801–2830.

Moghtadaei, M., H.J. Jansen, M. Mackasey, S.A. Rafferty, O. Bogachev, J.L. Sapp, S.E. Howlett, and R.A. Rose. 2016. The impacts of age and frailty on heart rate and sinoatrial node function. J Physiol. 594:7105–7126.

Nadim, F., V. Brezina, A. Destexhe, and C. Linster. 2008. State dependence of network output: modeling and experiments. J Neurosci. 28:11806–11813.

Norris, C.F., and A.V. Maltsev. 2023. Meaningful local signalling in sinoatrial node identified by random matrix theory and PCA. Journal of Physics: Complexity. 4:015003.

Okamura, A., I.K. He, A.V. Maltsev, R. Bychkov, S. Tagirova, M. Wang, A.V. Maltsev, M.D. Stern, E.G. Lakatta, and V.A. Maltsev. 2026. Cardiac Pacemaker Cells Harness Stochastic Resonance to Avoid Sinus Arrest. Circ Res. 139:e328905.

Proekt, A., V. Brezina, and K.R. Weiss. 2004. Dynamical basis of intentions and expectations in a simple neuronal network. Proc Natl Acad Sci U S A. 101:9447–9452.

Rosen, M.R., and L. Bergfeldt. 2015. Cardiac memory: The slippery slope twixt normalcy and pathology. Trends Cardiovasc Med. 25:687–696.

Shiferaw, Y., Z. Qu, A. Garfinkel, A. Karma, and J.N. Weiss. 2006. Nonlinear dynamics of paced cardiac cells. Ann N Y Acad Sci. 1080:376–394.

Tagirova, S., A.V. Maltsev, G.L. Baca, V.A. Maltsev, R. Bychkov, and E.G. Lakatta. 2026. Sinoatrial Node Impulses Emerge From Unique Synchronization Processing Solutions of Partially Stochastic Local Calcium Signals. JACC Clin Electrophysiol. 12:1799–1818.

Tsutsui, K., M.C. Florio, A. Yang, A.N. Wirth, D. Yang, M.S. Kim, B.D. Ziman, R. Bychkov, O.J. Monfredi, V.A. Maltsev, and E.G. Lakatta. 2021. cAMP-Dependent Signaling Restores AP Firing in Dormant SA Node Cells via Enhancement of Surface Membrane Currents and Calcium Coupling. Front Physiol. 12:596832.

Tsutsui, K., O. Monfredi, S.G. Sirenko-Tagirova, L.A. Maltseva, R. Bychkov, M.S. Kim, B.D. Ziman, K.V. Tarasov, Y.S. Tarasova, J. Zhang, M. Wang, A.V. Maltsev, J.A. Brennan, I.R. Efimov, M.D. Stern, V.A. Maltsev, and E.G. Lakatta. 2018. A coupled-clock system drives the automaticity of human sinoatrial nodal pacemaker cells. Sci Signal. 11:eaap7608.

Vinogradova, T.M., D.X. Brochet, S. Sirenko, Y. Li, H. Spurgeon, and E.G. Lakatta. 2010. Sarcoplasmic reticulum Ca^2+^ pumping kinetics regulates timing of local Ca^2+^ releases and spontaneous beating rate of rabbit sinoatrial node pacemaker cells. Circ Res. 107:767–775.

Vinogradova, T.M., Y.Y. Zhou, K.Y. Bogdanov, D. Yang, M. Kuschel, H. Cheng, and R.P. Xiao. 2000. Sinoatrial node pacemaker activity requires Ca^2+^/calmodulin-dependent protein kinase II activation. Circ Res. 87:760–767.

Vinogradova, T.M., Y.Y. Zhou, V. Maltsev, A. Lyashkov, M. Stern, and E.G. Lakatta. 2004. Rhythmic ryanodine receptor Ca^2+^ releases during diastolic depolarization of sinoatrial pacemaker cells do not require membrane depolarization. Circ Res. 94:802–809.

Wilson, I.A., M. Gallagher, H. Eichenbaum, and H. Tanila. 2006. Neurocognitive aging: prior memories hinder new hippocampal encoding. Trends Neurosci. 29:662–670.

Yaniv, Y., V.A. Maltsev, A.L. Escobar, H.A. Spurgeon, B.D. Ziman, M.D. Stern, and E.G. Lakatta. 2011. Beat-to-beat Ca^2+^-dependent regulation of sinoatrial nodal pacemaker cell rate and rhythm. J Mol Cell Cardiol. 51:902–905.

Younes, A., A.E. Lyashkov, D. Graham, A. Sheydina, M.V. Volkova, M. Mitsak, T.M. Vinogradova, Y.O. Lukyanenko, Y. Li, A.M. Ruknudin, K.R. Boheler, J. van Eyk, and E.G. Lakatta. 2008. Ca^2+^-stimulated basal adenylyl cyclase activity localization in membrane lipid microdomains of cardiac sinoatrial nodal pacemaker cells. J Biol Chem. 283:14461–14468.

